# Mitochondrial DNA subpopulation dynamics shape the cellular mutational landscape

**DOI:** 10.64898/2026.12.15.773960

**Authors:** Endri Mjeku, Dane M. Wolf, Patrick F. Chinnery, Nick S. Jones

## Abstract

Relaxed replication of mitochondrial DNA (mtDNA) can cause somatic mutation fixation, leading to cellular dysfunction. In studying this process, the mtDNA pool is typically assumed to be panmictic; however, recent evidence highlights the existence of multiple mtDNA subpopulations, including active and inactive molecules. Here, we bridge coalescent theory with stochastic models fitted to data, allowing us to quantify the effects of subpopulation dynamics and pulsatile replication on homoplasmy rates. Subpopulations influence homoplasmy rates through the ratio between the fraction of the past lineage spent active and fraction of the population currently active, which, under physiological parameterisations, can result in a 10-fold higher coalescent rate, and lower effective population size, than a homogeneous mtDNA pool. Cellular stress can induce subpopulation bottlenecking through a decreased active subpopulation size, or decreased intracellular mixing, accelerating homoplasmy formation without altering copy number or turnover. Therapeutic exogenous mtDNA is much more likely to fix if transplanted into the active subpopulation. Finally, noisy subpopulation structure drives fixation of high-carrying capacity mutants even when mutants are negatively selected.

**Significance Statement:** The spread of mitochondrial DNA (mtDNA) mutations has been linked to aging and pathology. To limit their spread, candidate cellular therapies focus on increasing the total number of mtDNA or decreasing their rate of turnover. Here, we uncover two new axes of cellular control arising from subpopulations of mtDNA: the relative sizes, and level of mixing, between subpopulations.

Accounting for this structure, mutation spread can be 10-fold faster than otherwise expected. Moreover, mutation spread can be silently accelerated through bottlenecks arising from subpopulations despite no change to turnover and copy number. These modalities give new avenues for therapeutic intervention: from increasing the chance of retention of exogenously planted mtDNA to targeting levels of mixing to decrease mutation buildup.

## Introduction

Mitochondria are a bioenergetic hub of the cell, and, as a byproduct of their bacterial origin, contain typically hundreds to thousands of copies of mitochondrial DNA (mtDNA) within human cells (1, 2). Encoding key subunits of the electron transport chain (3), maintenance of this pool of mtDNA is essential, and is achieved, in part, dynamically, with mtDNA continuously being turned over via *relaxed replication* (4), a process by which mtDNA molecules are thought to randomly replicate and to degrade independently of the cell cycle. On the other hand, this same stochastic birth-death process can also provide a means for mutant mtDNA to spread throughout the cell, via chance repeated replication (5), in turn driving pathology by impairing oxidative phosphorylation (OXPHOS) (6, 7). This process has been implicated in cancer (8, 9), ageing (7, 10–12), and neurodegenerative diseases (13–15). Such mutants can coexist with wild-type mtDNA within the same cell, with their relative proportion known as the cell’s *heteroplasmy* level, and their impact is most felt when the proportion of mutant mtDNA exceeds a threshold of 60– 90% heteroplasmy before OXPHOS is markedly impaired (5, 7, 16). Studying this stochastic birth-death process and its effect on heteroplasmy dynamics is therefore crucial in gaining a detailed understanding of mtDNA-related pathology and ageing (17).

In modelling the neutral spread of mtDNA variants, the mtDNA population is typically assumed to be a panmictic pool of mutant and wild-type molecules evenly distributed throughout the cell, with every mtDNA acting identically and equally likely to replicate and degrade (10, 18, 19). With this assumption, principles can be derived mathematically to analyse heteroplasmy dynamics and the speed at which mutations spread to fixation or *homoplasmy*. Recent evidence, however, gives strong reason to believe that mtDNA, in fact, exists in a highly heterogeneous state, with multiple subpopulations undergoing distinct dynamics. Indeed, one would not expect the properties of mitochondria to be uniformly distributed along long, thin cells such as neuronal axons; for instance, both high and low heteroplasmy levels have been observed in the same muscle cell (20). This heterogeneity is not limited to such cell types, however, with evidence arising from many strands, including differing levels of mtDNA mitochondrial transcription factor A (TFAM) compaction with differing transcriptional and replication properties (21–24), heterogeneous subcellular mtDNA spatial distributions (2, 25, 26), mutational data (27, 28), and high-resolution imaging together with mathematical modelling fits (2, 22). Emerging consensus from such studies is that at least two subpopulations of mtDNA exist, likely defined by their state of compaction, with compacted, replication inactive mtDNA (the majority of the population) being potentially more degradation active than uncompacted replicative mtDNA. Moreover, ‘bursty’ or pulsatile replication could be prominent within mtDNA molecules, where a recently replicated mtDNA is likely to begin replicating immediately (2), giving another potentially influential factor on the dynamics of mutant spread.

Despite strong precedent for multiple subpopulations, an understanding of their effects on heteroplasmy dynamics is lacking. For this, we turn to coalescent theory. This framework allows us to study the subcellular mtDNA lineage tree (10, 29, 30), which, since a mutated ancestral lineage will pass this mutant onto its descendants, determines the dynamics of mutation spread. The rate of coalescence, or the rate at which two mtDNA lineages within the same cell reach common ancestry, is precisely this speed of genetic drift, and dictates how quickly homoplasmies accumulate, making it our primary object of interest. Although coalescent models with multiple subpopulations, or ‘demes’, have been studied extensively under the structured coalescent (29, 31, 32), they have not yet been applied to mtDNA dynamics. Further, in such models, deme sizes are typically taken to be independent of all other underlying parameters; in contrast, varying a parameter (a replication or degradation rate, for instance) in a stochastic-mechanistic model of mtDNA will cause the deme size to change as an emergent parameter (2), inducing a complex and multifactorial effect on the coalescent rate.

Here, we decode the effects of subpopulation dynamics for non- or slowly-proliferating cells (including ageing-relevant post-mitotic cells (33)), finding analytically that a large active pool, or strong levels of intracellular mixing between subpopulations, are both key to reducing the coalescence rate, and that increasing mixing can in turn be interpreted as increasing the efficacy of the inactive population as a mechanism for buffering against mutational buildup in the active pool. Altering these levels of active molecules and mixing temporarily by adjusting subpopulation migration rates, simulating periods of notional stress, can create bottlenecks which drive mutant fixation despite a constant mtDNA copy number and turnover rate. Alongside this, we find that subpopulation structure has a strong bearing both on the efficacy of exogenous mtDNA therapies (34–36), with a far higher probability of exogenous mtDNA retention (fixation) if added to the active subpopulation, and in facilitating the spread of high carrying capacity (large maximum population size) mutations even when they are selected against, known as stochastic survival of the densest (SSD) (37). Overall, we highlight and quantify, using a highly general analytic framework alongside stochastic mechanistic simulations fit to data, the wide-reaching implications of subpopulation dynamics on mutation spread, heteroplasmy dynamics, and cellular therapies.

## Results

### Mutant accumulation is modulated by classical, subpopulation, and bursting factors

We begin with a generalisation of the stochastic model from Wolf et al. (2), consisting of three subpopulations of mtDNA: replicating, inactive/quiescent, and active, with population sizes *N_r_*, *N_q_*, *N_a_* respectively, with per-capita rates of movement between them specified by Poisson processes (Fig. 1A). We assume that only active molecules can replicate (i.e., move into the replicating population), modulated by a per-capita birth rate *λ_b_*; however (generalising Wolf et al.) we allow every subpopulation to degrade with different per-capita rates (*μ_d_*_,*r*_, *μ_d_*_,*q*_, *μ_d_*_,*a*_, respectively), and introduce a rate of movement *μ_a_*^′^ from the inactive subpopulation back to the active alongside the rate *μ_a_* from the active to the inactive. The rate at which molecules finish replicating is given by rate *μ_r_*, and preferential replication is incorporated into the model via a probability 1 − *p* that a molecule that has finished replicating begins replicating again (i.e., one of its daughters remains in the replicating population, while one moves to the active population): *p* ≠ 1 thus allows for bursts of replication. All Poisson rates are constant other than the birth rate *λ_b_*, which varies as a function of copy number *λ_b_* = *μ_b_* + *f*(*N_opt_*, *N*), where *N_opt_*, *N* = *N_r_* + *N_a_* + *N_q_* are the optimum, and total copy number, respectively, to maintain copy number control (SI Appendix 1A). This model is sufficiently general to capture the features of subpopulation structure identified in the literature: predominantly one subpopulation replication-active (2, 21–23, 27, 28), differing rates of degradation between subpopulations (2, 22, 27, 28), and preferential replication (2). These existing models can be considered sub-models of our model defined here (see SI Appendix Section 1B.1). This model is suited to post-mitotic cells or cell lineages where cellular proliferation is significantly slower than mtDNA proliferation so that the influence of the cell-cycle on mtDNA replication can be neglected.

**Figure 1.**
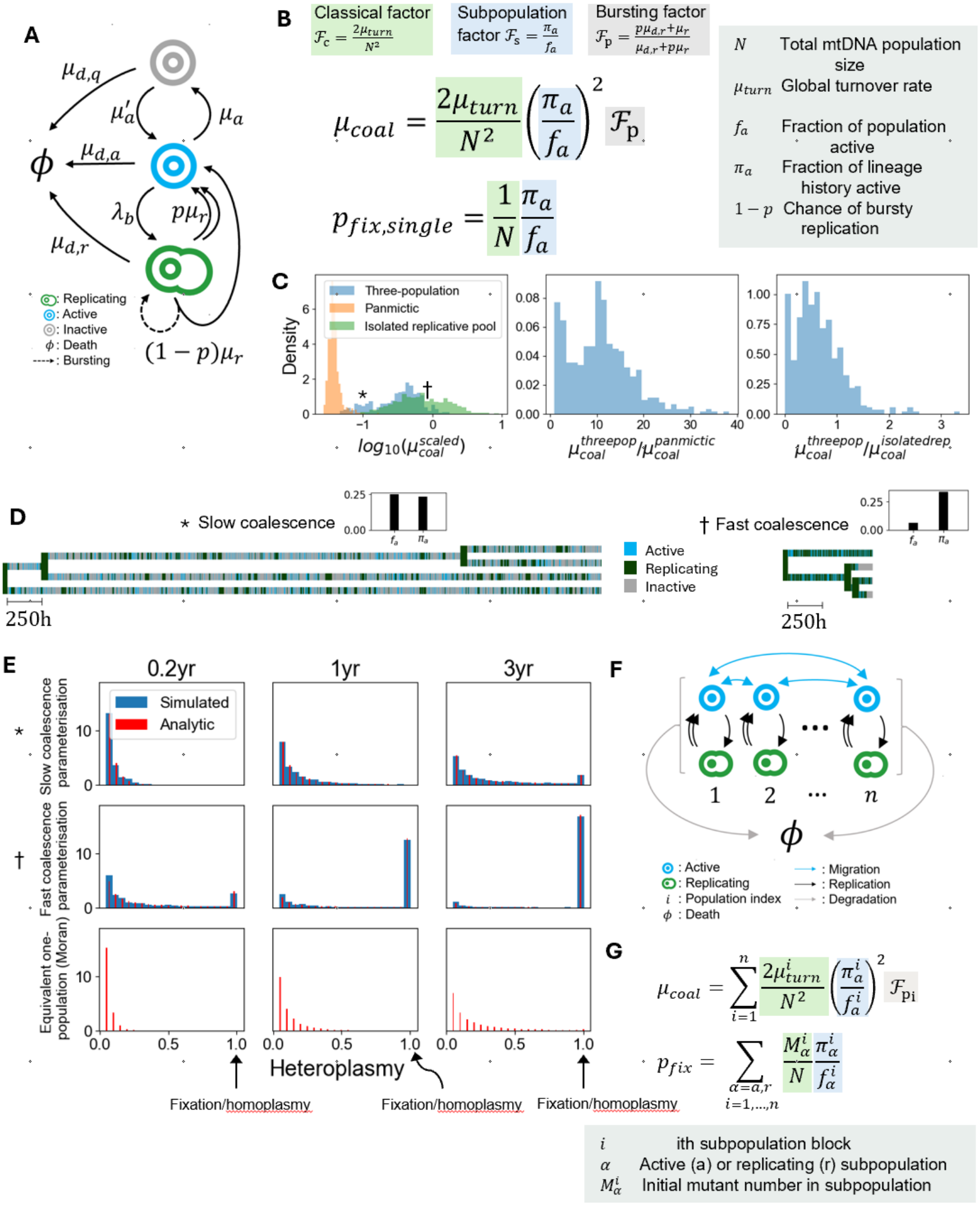
Subpopulation structure and bursting drive the coalescent rate beyond only turnover and copy number A, Diagrammatic representation of the three-population model for the mtDNA lifecycle, including 1) a replicating subpopulation, 2) an active but not currently replicating subpopulation, and 3) an inactive/quiescent subpopulation. The model allows single molecules to undergo bursts of replication. Arrows indicate events moving a molecule from one subpopulation to another, with label being the per-capita rate of those events. Two arrows indicate doubling, and each arrow denotes the destination of one of the two daughter molecules. **B,** Equation governing the coalescent rate, and its decomposition into classical, subpopulation, and bursting factors, along with equation governing active mutant fixation probability, and its respective decomposition. **C,** Posterior distribution of *μ_coal_^scaled^* = *Nμ_coal_* (*μ_coal_* with its dependence on *N* removed) for the three-population model, panmictic model (Moran model with the same copy number and turnover) and isolated replicative subpopulation (Moran model with same turnover but copy number equal to the active/replicating pool) (left); and their ratios (middle and right) showing that subpopulation structure buffers the replicative pool against mutations, but not as much as a panmictic pool, and large posterior variation driven by subpopulation parametric variation. **D,** Representative trees from slow and fast coalescence parameterisations with virtually identical turnover rates and population sizes. **E,** Simulated and analytic site frequency spectra from parameters of D), along with their equivalent Moran model, showing far higher homoplasmy rates for the high coalescent rate parameterisation. **F,** Schematic of a generalised 2*n*-population model. **G,** Associated coalescent rate and fixation probability equation.

With this model defined, let *μ_turn_*: = *μ_r_N_r_* be the global turnover rate (SI Appendix Section 1A), and define 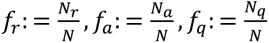 to be the relative subpopulation proportions. If we select any sample of mtDNA from within a single cell, the molecules will have an ancestral history, with some mtDNA molecules sharing a common ancestor more recently in history than other mtDNA molecules, but all, eventually, ‘coalescing’ (i.e., lineage paths joining) to the same common ancestor. This defines the subcellular mtDNA population’s ancestral lineage, or coalescent, tree. Notably, every cell will have a different lineage tree corresponding to its different mtDNA population history (10, 11, 30, 38). The coalescent rate, *μ_coal_*, or the rate at which two lineages reach common ancestry, governs the length of this tree, with a larger coalescent rate leading to a shorter tree, and a faster spread of mutants to fixation, and a smaller coalescent rate leading to a larger tree, and a slower mutant spread. The coalescent rate is thus the key object of study, and its form is given by (derivation in SI Appendix Sections 2A-2C) (Fig. 1B):

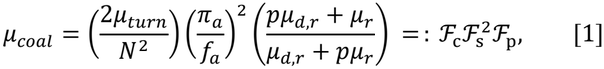

where *π_a_* is the proportion of time a lineage spends in the active subpopulation. *μ_coal_* can be seen to be the product of three factors, each with their own interpretation. The *classical* factor *F_c_*: 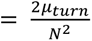 is precisely the rate of coalescence for a model with a single homogeneous population of mtDNA with population size *N* and turnover rate *μ_turn_*, e.g., a Moran model (29). In a Moran model, every molecule of mtDNA is equally likely to replicate and degrade and do so at equal global rates *μ_turn_*: we will use this as a comparison model throughout. The addition of subpopulation structure necessitates a correction term given by the *subpopulation* factor 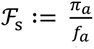, and interestingly, is given by the ratio between the proportion of time an mtDNA molecule spends in the active subpopulation backwards in time (*π_a_*) versus forwards in time (*f_a_*) (i.e., the proportion of time its lineage is active versus the active subpopulation proportion). Finally, preferential replication adds a final *bursting* factor 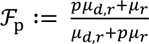 but also implicitly influences the subpopulation structure encapsulated in ℱ_s_ (see Equation 5). One can see this distinction between the three terms by removing each of the factors in turn: removing preferential replication (setting *p* = 1) removes the bursting factor (ℱ_p_ = 1), and removing subpopulation structure (allowing *f_q_*, *f_r_* → 0, *f_a_*, *π_a_* → 1) removes the subpopulation factors (ℱ_s_ → 1), leaving us with the classical factors and a simple Moran model (for example). One can alternatively view this change in coalescent rate as a change in *effective population size* (29), with the ratio between the effective population size of the three-population model and a Moran model being 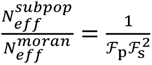 Alongside the coalescent rate, we can also derive the *fixation probability* of a mutant, given that it originates in the active subpopulation:

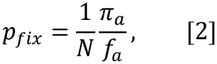

seeing, again, the form of a classical term 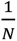, the fixation probability in a Moran model, corrected by a subpopulation term, 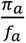 If the active subpopulation is instead initialised with *M_a_* mutants, this fixation probability becomes 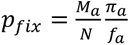. If, instead, the mutant is initialised in the replicating or inactive subpopulation, an extra ‘mixing’ factor appears in this equation (*m_r_*, *m_q_* respectively, see definition before Equation 5).

Having derived *μ_coal_*, we sought to probe its value under physiological parameterisations and compare how it differs from a pool where all mtDNA molecules have equal replication and degradation properties (i.e., a panmictic pool – a Moran model with same turnover rate *μ_turn_* and population size *N*) as well as a panmictic pool but consisting only of the active/replicating molecules (i.e., a Moran model with the same turnover rate *μ_turn_*, but population size *N_r_* + *N_a_*). To that end, we fit our three-population model to the pulse-chase experiments of human quiescent fibroblast cells of Wolf et al. (2) using Approximate Bayesian Computation, with their same methodology (SI Appendix Section 3A, see Fig. S2-3 for posteriors and validation), and computed posterior distributions of the *scaled* coalescent rate, *μ_coal_^scaled^*: = *Nμ_coal_* , i.e., the coalescent rate with its dependence on *N* removed (note that *μ_turn_* = *Nf_r_μ_r_* scales with *N*, so that *μ_coal_* scales with 1/*N*) (Fig. 1C). We observe that the rate of coalescence is, on average, 10.8 times larger than that of the panmictic model, and correspondingly, the effective population size is 10.8 times smaller. Naïvely combining experimentally observed turnover and total copy number therefore gives a misleading impression of the rates of coalescence. Despite this, the coalescent rate is 65% (or 1.5-fold lower) that of a panmictic pool of copy number equal to the combined active/replicating subpopulations (Fig 1C). This suggests that the addition of many inactive mtDNA molecules acts as a buffer against somatic mutation accumulation from proliferation of the active pool, but that this buffer is not nearly as strong as estimates assuming the whole cell is panmictic would suggest. Looking further at the standard deviation, we see a far higher spread in the three-population coalescent rate (*σ* = 0.28) than the panmictic coalescent rate (*σ* = 0.01), despite the same variability in turnover. Overall, this suggests that not only does subpopulation structure increase the coalescent rate with respect to a panmictic pool under biological parameterisations, but also, given that the richer model increases our uncertainty about possible coalescent rates, that different subpopulation structures can drastically alter the coalescent rate even when holding the classical factors constant.

To visualise different versions of subpopulation-induced variation in coalescent rate, we selected two parameterisations with virtually equal turnover rates (within 10^−5^), but drastically different coalescent rates, and forward simulated lineage trees using our stochastic model with total population size *N* set to be the same, observing markedly different tree lengths despite near-identical classical factors (Fig. 1D). Naïve fits based on experimental evidence of turnover and copy number alone would not distinguish these two. Going further, we forward simulated site frequency spectra (i.e., the distribution of mutant heteroplasmies within a single cell) over different lengths of time by adding a mutation onto the daughter molecule of each replication event with probability *u* = 0.00066 (or 4 × 10^−8^ per base (10, 39)) (Fig. 1E), and used truncated coalescent theory(10, 38) (Methods) combined with Equation 1 to compute an analytic site frequency spectrum. We see a much faster increase in average heteroplasmy and in the accumulation of fixed mutants in the fast-coalescent rate parameterisation than both the slow-coalescent rate parameterisation and the equivalent Moran process, as well as good agreement between simulated and analytic spectra. Overall, this demonstrates that the coalescent rate, and thus rates of mutant spread, are strongly influenced not only by classical factors ℱ_c_, but also by subpopulation ℱ_s_ and bursting factors ℱ_p_.

Finally, some models suggest that there could be replication in both subpopulations (22), and studies in various cell types suggest multiple distinct functional mitochondria across the cell (40–43), introducing the possibility of more subtypes of mtDNA. We thus further generalised our three-population model to a 2*n*-subpopulation model (Fig. 1F, Fig. S1), consisting of *n* active subpopulations, each of which consists of a corresponding replicating subpopulation, and distinct birth, degradation, preferential replication, and migration rates. We find that in this case Equation 1 readily generalises into the sum of the coalescent rates of each of the subpopulations (SI Appendix Section 2B) (Fig. 1G):

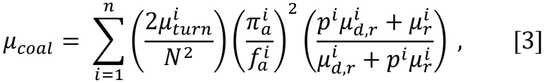

where *i* indexes the *i*th active-replicating subpopulation pair, demonstrating a straightforward generalisation to more complex models. The fixation probability can be similarly generalised: suppose that a mutant has initial mutant number 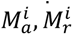 in the *i*th active, and replicating subpopulation, respectively, for each *i*. Then

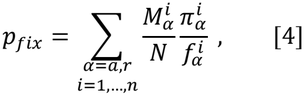

i.e., the fixation probability is the sum over the initial heteroplasmies and their subpopulation factors.

## Subpopulation sizes and intracellular mixing control the subpopulation factor of the coalescent rate

Returning to the three-population model, the classical factor 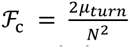 can be deconstructed into two interpretable subfactors: the turnover rate *μ_turn_* and population size *N*. Given that subpopulation and bursting factors drive wide variation in the coalescent rate (Fig. 1C-E), we sought to isolate similar key, interpretable subfactors of the subpopulation factor 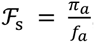, and examine the role of preferential replication *p* in the bursting factor. Starting with the subpopulation factor, we computed *π_a_* analytically, finding that the lineage dwell time proportions satisfy *π_r_*: *π_a_*: *π_q_* = *m_r_f_r_*: *f_a_*: *m_q_f_q_*, where we define 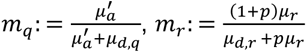 to be *mixing* coefficients between the active-inactive populations, and replicating-active populations, respectively. Substituting into Equation 1, we obtain (SI Appendix Section 2D):

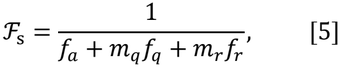

where we recall that *f_r_*, *f_a_*, *f_q_* are the replicating, active and inactive/quiescent subpopulation proportions, respectively. We first focus on the interplay between *f_a_*, *f_q_* and *m_q_*. *m_q_* is precisely the probability that an inactive molecule moves to the active state rather than degrading, quantifying a form of mixing between the two subpopulations. It is clear from Equation 5 that the larger this mixing coefficient, the smaller the subpopulation factor, and thus the smaller the coalescent rate, all other parameters held constant. Further, since *m_q_* ≤ 1, Equation 5 implies that the subpopulation term also drops the larger *f_a_* is in relation to *f_q_*, or in other words, the more active and less inactive molecules there are. This isolates two interpretable coalescent subfactors, mixing and subpopulation proportions, underlying the subpopulation factor (Fig. 2A). In fact, these subfactors are two sides of the same coin. Allowing the active subpopulation to engulf the inactive, (i.e., taking the limit as *f_q_* → 0 and *f_a_* → 1 − *f_r_*) has an identical effect to maximising active-inactive mixing (i.e., taking the limit as *m_q_* → 1), both yielding the *two-population limit,* where the coalescent rate is minimised (Fig. 2B):

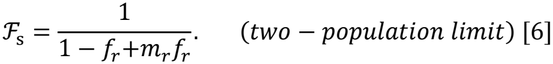

**Figure 2.**
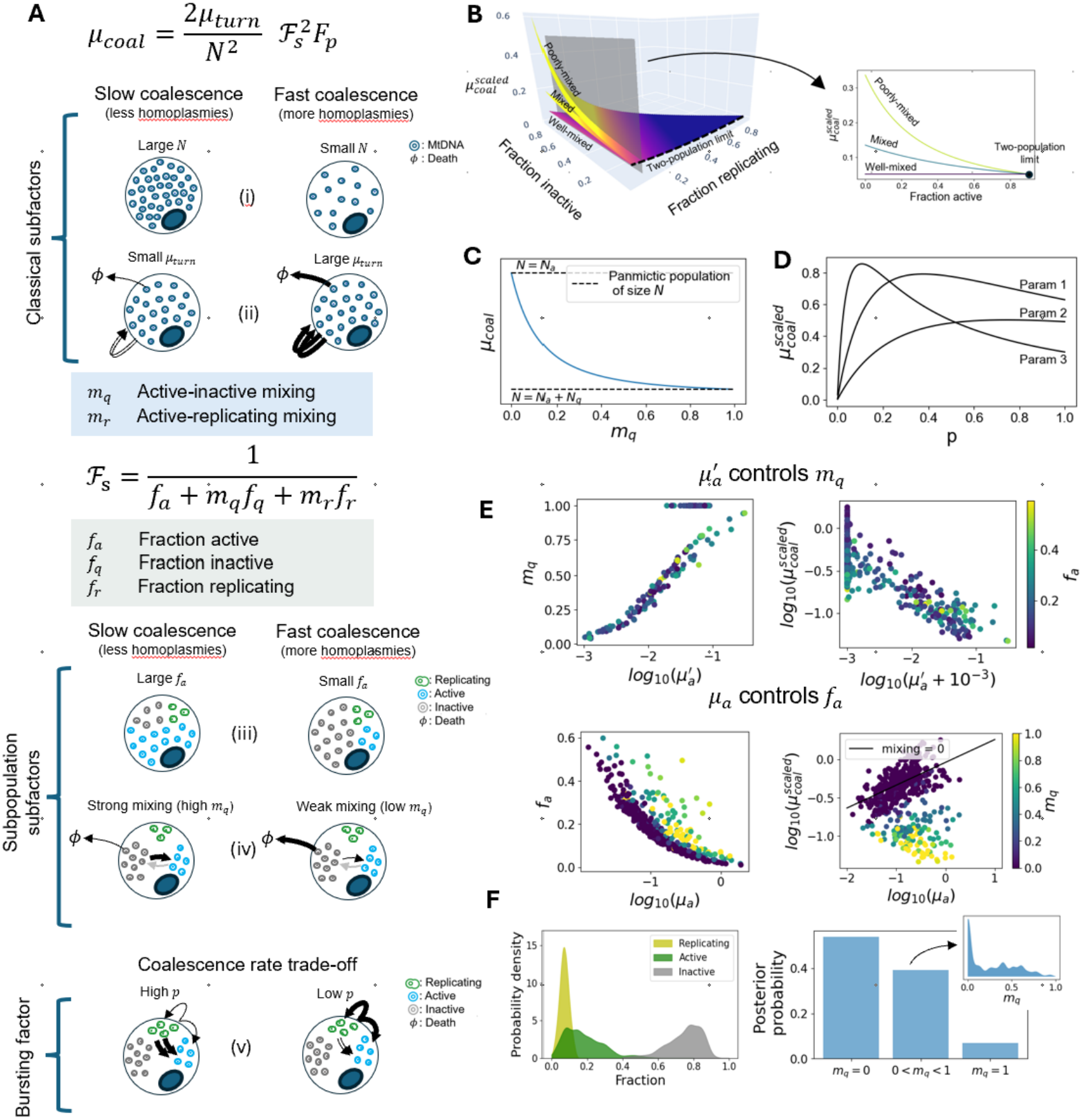
An increased active subpopulation proportion and intracellular mixing reduces the rate of homoplasmy buildup. A, Three key factors control the coalescent rate: classical, subpopulations, and bursting, and can be broken down into subfactors. Classical subfactors that drive homoplasmy buildup: 1) small population size *N*, 2) high turnover rate *μ_coal_*; subpopulation subfactors that drive homoplasmy buildup: 3) small active subpopulation proportion *f_a_*, 4) low active-inactive mixing *m_q_*. The effects of bursting are non-monotonic (see Fig. 2D). **B,** *μ_coal_^scaled^* = *Nμ_coal_* (*μ_coal_* with its dependence on *N* removed) as a function of the subpopulation proportions for different levels of mixing, assuming fixed *μ_turn_* (Methods). Decreasing the inactive population to 0 (two-population limit) is mathematically equivalent to being well mixed. **C,** *μ_coal_* as a function of mixing *m_q_*, assuming instantaneous and no preferential replication. No mixing is equivalent to a panmictic (Moran) model with *N_a_* molecules, while strong mixing is equivalent to a panmictic (Moran) model with *N_a_* + *N_q_* molecules. **D,** *μ_coal_^scaled^* as a function of bursting *p* for three different posterior parameters, displaying non-monotonic behaviour. **E,** Joint posterior distributions of migration parameters *μ_a_*, *μ_a_*^′^ with subpopulation factors *f_a_*, *m_q_*. Strength of migration parameters correlate with subpopulation factors (left) which in turn control the rate of coalescence (right). **F,** Posterior distributions of the subpopulation sizes and active-inactive mixing, showing a small active subpopulation and low mixing, in general, driving up the coalescence rate.

This is intuitive: if two subpopulations are sufficiently well mixed, they are effectively one subpopulation. Alternatively, one can view this phenomenon as the inactive subpopulation buffering against somatic mutation buildup in the active subpopulation and reducing its likelihood of reaching homoplasmy, with the strength of the buffering dependent on the level of intracellular mixing. To illustrate this point, it is instructive to remove the obscuring effects of non-instantaneous and preferential replication (by setting replication to be instant *μ_r_* → ∞ ⇒ *f_r_* → 0 and switching off bursting *p* = 1 ⇒ ℱ_p_ = 1). We then get 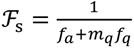, and (Fig. 2C):

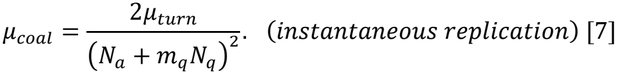

This is precisely the rate of coalescence of a panmictic Moran model with population size *N* = *N_a_* + *m_q_N_q_*. From this equation we see that if we begin with a panmictic pool of *N_a_* molecules, then with no mixing (*m_q_* = 0), adding additional inactive molecules does not provide any buffer, and the system continues to accumulate somatic burden as if it were a single replicative population of size *N* = *N_a_*. In contrast, under strong mixing (*m_q_* = 1), adding an additional *N_q_* inactive molecules acts as a strong buffer, in fact equivalent to adding *N_q_* active molecules, with the system acting as if it were a single replicative population of size *N* = *N_a_* + *N_q_*. This demonstrates the importance of mixing when determining the effectiveness of the inactive population as a somatic mutation buffer. Reviewing the ‘fast’ and ‘slow’ coalescence rate parameterisations of Fig. 1D, E through this new lens of mixing and active subpopulation sizes, it becomes clear why their coalescence rates differ so much despite the same turnover rate and total population size: the slow parameterisation has a larger active subpopulation and high mixing (*f_a_* = 0.25, *m_q_* = 0.9), i.e., a large replicative pool buffered well, while the fast parameterisation has the opposite (*f_a_* = 0.065, *m_q_* = 0.0), i.e., a small replicative pool not buffered at all.

The effect of preferential replication *p* is more nuanced. Decreasing *p* will decrease ℱ_s_ through increasing *m_r_*, but will also directly increase ℱ_p_, therefore decreasing the subpopulation factor but increasing the bursting factor, leading to competing effects on *μ_coal_*. In practice, we find that for physiological parameterisations, switching on preferential replication by decreasing *p* from 1 will initially increase the coalescent rate as active molecules are now able to coalesce with replicating as well as other active molecules, but decreasing *p* further will force a decrease in coalescence rate as two lineages will spend the majority of their history replicating and thus unable to coalesce with each other (Fig. 2D) (Supplementary Information Section 2.4.1).

Given the unambiguous effects of the subpopulation subfactors *f_a_* and *m_q_*, and their larger posterior correlation to the coalescence rate in comparison to *p* (Fig. S4), we focus our attention here. To this end, we studied which cellular parameters most strongly drive these two subfactors for cells at equilibrium by probing the posterior distribution of the three-population model fit. We see that the two migration parameters *μ_a_*, *μ_a_*^′^, moving molecules from the active to inactive subpopulations, and vice-versa, respectively, correlate most strongly with *f_a_*, *m_q_*, respectively, which in turn drive the coalescent rate, as analytically predicted (Fig. 2E). Other parameters had no or little posterior correlation to the coalescent rate (Fig. S4). Finally, plotting posteriors over *f_a_*, *m_q_* reveal that, in general and according to this inference, cells tend to be poorly mixed (posterior mean *m_q_* = 0.17 ± 0.01) and with a small active subpopulation (posterior mean *f_a_* = 0.18 ± 0.005), placing them in the higher coalescent rate regime (Fig. 2F). Viewed differently, the inactive pool will only produce a mild buffer against somatic mutants given the low levels of mixing, as we previously observed (Fig 1C). Overall, this analysis indicates that subpopulation-based effects on the coalescent rate are minimised by increasing the size of the active pool, or increasing the mixing from the inactive pool back to the active, and that these subpopulation factors are modulated by the migration rates.

## Temporary cellular stress can increase mutation fixation through subpopulation bottlenecks even with constant total copy number and turnover

MtDNA copy number (44, 45) and turnover rate (46) bottlenecks (i.e., classical bottlenecks) driving heteroplasmy variation have been explored within the context of germline mutants. Given our analysis, we reasoned that similar bottlenecking effects could be achieved through alterations in the subpopulation subfactors; active subpopulation size *f_a_*, and mixing *m_q_*, rather than, or alongside, the classical subfactors; copy number *N* and turnover *μ_turn_*. We term these kinds of bottlenecks *subpopulation bottlenecks* and turn to simulation to explore their effects on the somatic mutational profile. We simulate two regimes of bottlenecking: a sustained mid-life bottleneck, corresponding to a sustained period of cellular stress; and multiple sequential short-lasting bottlenecks, corresponding to repeated short-lived cellular stressors (Fig. 3A). Crucially, these bottlenecks need not involve a change in copy number or turnover, relying solely in changes to the subpopulation subfactors *f_a_*, *m_q_*. Within these two regimes, four parameter bottlenecks were simulated: in the first, the subpopulation subfactors (active proportion *f_a_*, mixing *m_q_*) were altered, while the (equilibrium) classical subfactors (copy number *N*, turnover *μ_turn_*) were kept constant, called the ‘subpopulation-only bottleneck’ (achieved by altering the parameters *μ_a_*^′^, *μ_b_*, *μ_d,q_* appropriately, see SI Appendix Section 3C). In the remaining three parameter bottlenecks, we altered one or both migration parameters (increasing *μ_a_*, decreasing *μ_a_*^′^, or both), which in turn induced changes in both the subpopulation and classical subfactors.

**Figure 3.**
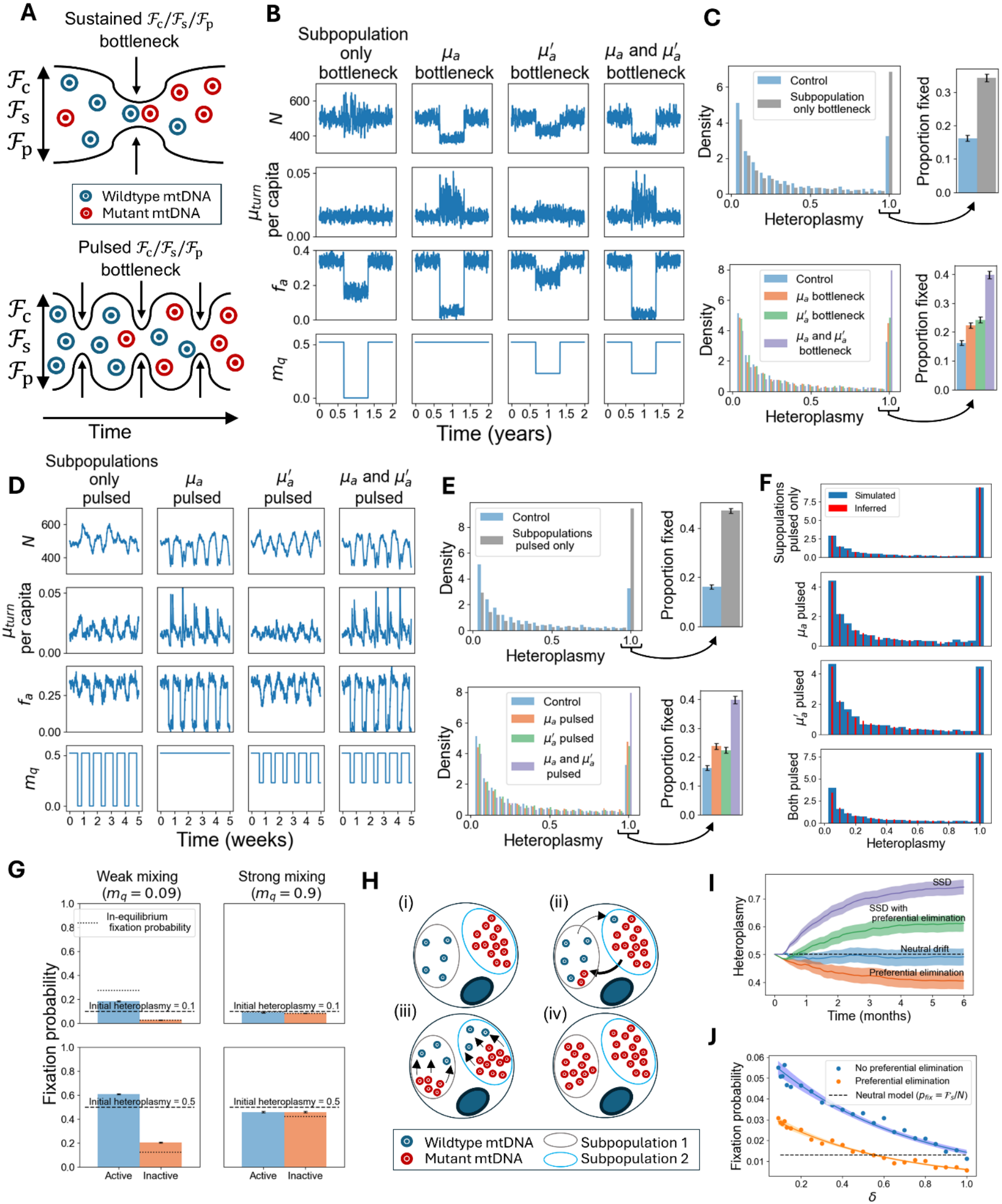
Homoplasmies can be accelerated by subpopulation bottlenecks and stochastic survival of the densest for mutant mtDNA, and by active subpopulation placement for therapeutic exogenous mtDNA. A, Bottlenecking schematic: a sustained bottleneck is applied for the central third of the cell’s lifespan, versus a short bottleneck repeatedly throughout its lifespan. B, Coalescent factors over time during a (from left to right) subpopulation only, *μ_a_*, *μ*^′^_a_, *μ_a_*& *μ*^′^_a_ sustained bottleneck. **C,** Site frequency spectra induced by bottlenecking, displaying increased homoplasmy rates in all cases. **D,** Coalescent factors over time during repeated (from left to right) subpopulation only, *μ_a_*, *μ_a_*^′^, *μ_a_* & *μ_a_*^′^ pulsed bottlenecks. **E,** Site frequency spectra induced by pulsed bottlenecking, displaying increased homoplasmy rates in all cases. **F,** Pulsed bottleneck site frequency spectra can be well modelled by the analytic spectra of a single inferred coalescent rate. **G,** Fixation probability of exogenous mtDNA transplanted in the active versus inactive subpopulations, for a high-mixing (*m_q_* = 0.9) and low-mixing (*m_q_* = 0.09) parameterisation, and initial heteroplasmies ℎ*_init_* = 0.1, 0.5. For low levels of mixing, fixation probability is far higher when mtDNA is added to the active subpopulation. **H,** Schematic of stochastic survival of the densest (SSD) in a cell with two replicative subpopulations, where a mutant with higher carrying capacity (denser) has fixed in one subpopulation. The mutated subpopulation has a higher copy number (i), causing more mutant migration than wild-type migration, assuming constant per-capita migration rates (ii). Once a dense mutant migrates, the smaller copy number of the wild-type subpopulation results in a higher fixation probability than if a wild-type molecule migrates to the high copy number mutated subpopulation (iii), resulting in more likely fixation of mutants (iv). **I,** Heteroplasmy over time of a mutant experiencing neutral drift, preferential elimination, SSD, and SSD with preferential elimination, for a representative posterior parameter. Data represent means and standard errors over 1000 simulated cells. **J,** Fixation probability as a function of the strength of SSD (smaller *δ* is stronger) with and without preferential elimination. Data points represent proportion fixed out of 10000 simulated cells.

Following the bottlenecks, changes in the classical and subpopulation subfactors: turnover rate per-capita, copy number, active subpopulation proportion, and mixing, as well as the site frequency spectrum (and correspondingly the homoplasmy rate), were visualised.

In the sustained bottleneck, we see that, by construction, the subpopulation-only bottleneck maintains the same steady-state classical subfactors *N*, *μ_turn_* throughout, only temporarily dropping the subpopulation subfactors *f_a_*, *m_q_* (Fig. 3B). A drop in the either subpopulation subfactor should increase the coalescent rate, in theory, and indeed, we see that although turnover and copy number remain constant, this bottleneck induces a significantly higher rate of homoplasmies (0.34 ± 0.01 versus 0.16 ± 0.01) (Fig. 3C). Altering instead only the migration parameters *μ_a_*, *μ_a_*^′^ shifts not only the subpopulation subfactors, but also the classical subfactors: increasing *μ_a_* induces a temporary drop in *N* and *f_a_*, and a temporary increase in *μ_turn_* per-capita (Fig. 3B); notably, each of these effects should theoretically act in tandem to increase the coalescence rate. Decreasing *μ_a_*^′^ acts similarly but affects a different subset of three coalescent subfactors; decreasing mixing *m_q_* rather than increasing *μ_turn_* (still acting to increase the coalescence rate), while when both parameters are altered, all four subfactors act in unison (Fig. 3B). In all cases, the homoplasmy rate is driven up compared to the non-bottlenecked model, with the starkest effect being felt when both parameters are altered (Fig. 3C). In the short-lived sequential bottlenecks, the four coalescent subfactors are influenced similarly to the extended bottleneck, oscillating between the pulsed and the non-pulsed state (Fig. 3D), and we again see an increased homoplasmy rate in every case (Fig. 3E) (even though in this case, transients between successive parameter alterations is more present, in the subpopulation-only bottleneck, for instance). Pulsing other parameters had interesting effects, causing some of the coalescent factors to increase the coalescent rate and some to decrease (Fig. S5). Finally, we found that the site frequency spectra of the pulsed models fit the site frequency spectrum of a single coalescent rate model well, suggesting that regular, strong cellular stressors are genetically equivalent to a constant state of mild cellular stress (Fig. 3F). Overall, these simulations and analytics suggest that cellular stress can impact somatic coalescent rates not only through copy number and turnover rate bottlenecks, but also through subpopulation bottlenecks achieved through decreased levels of mixing or lower amounts of active molecules, and that these subfactors can combine to achieve a stronger effect.

## Therapeutic exogenous mtDNA is more likely to be retained if added to the active subpopulation

MtDNA transplantation is a promising cellular therapy whereby exogenous healthy mtDNA is introduced into a cell with a compromised mtDNA pool with the aim of aiding in its function (34–36). If enough healthy mtDNA is added, this is hoped to push the compromised native mtDNA heteroplasmy down to below the threshold for dysfunction and rescue ordinary mitochondrial function from both large-scale deletion and point-mutation-induced disorders (47–49). A major challenge with this approach is genetic drift: given the introduction of exogenous mtDNA, the native mtDNA will have some probability of fixation, eliminating the newly introduced mtDNA and rendering the therapy unsuccessful (50, 51). Likewise, the exogenous mtDNA will have some probability of fixing, which we wish to maximise.

In equilibrium, using Equation 4, we computed that a mutant with initial heteroplasmy ℎ has an additional 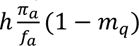 (1 − *m_q_*) probability of fixing if it is entirely contained within the active population rather than the inactive (SI Appendix Section 3D). This quantity is nonnegative, and heavily dependent on mixing *m_q_*, thus, the less well mixed the subpopulations are, the more beneficial it is for the mutant to begin in the active subpopulation. Notably, since we infer cells to have low levels of mixing on average (Fig. 2F), this implies that in practice, the efficacy of therapies could be strongly dependent on the subpopulation initialisation of exogenously delivered mtDNA. Exogenous mtDNA therapies, however, are not typically administered in equilibrium, rather, the mtDNA is added on top of the native pool, pushing the cell above its optimum copy number temporarily. To simulate this, we selected a low (*m_q_* = 0.09) and high (*m_q_* = 0.9) mixing parameterisation and added all exogenous mtDNA either to the inactive subpopulation, or to the active subpopulation. We did this for initial heteroplasmies ℎ*_init_* = 0.1, ℎ*_init_* = 0.5 (initial copy number *N* = 100, with an additional 11, or 100 mutant mtDNA, respectively) and simulated 10,000 times, computing the proportion of simulations where the exogenous mutant fixed (Fig. 3G) (Methods). We see that when mixing is weak, the exogenous mtDNA is far more likely to fix if added to the active subpopulation, both for ℎ*_init_* = 0.1 (*p_fix_* = 0.19 ± 0.005 for active, *p_fix_* = 0.028 ± 0.002 for inactive), and for ℎ*_init_* = 0.5 (*p_fix_* = 0.61 ± 0.005 for active, *p_fix_* = 0.20 ± 0.005 for inactive) (see also Fig. S6 for copy number trajectories). When mixing is strong, on the other hand, we see little difference between the fixation probabilities. Regardless of mixing, the fixation probability increases the larger the initial heteroplasmy, and in general, the difference between the active and inactive fixation probabilities also increases (Fig. S7). We also compare to the equilibrium probability of fixation, i.e., the probability of fixation of a mutant of the same initial heteroplasmy ℎ*_init_* but with copy number kept at its equilibrium *N* = 100, initialised either in the active or inactive population (where appropriate: ℎ*_init_* must be less than the subpopulation fraction). We find that, generally, the out-of-equilibrium fixation probability aligns with the equilibrium fixation probability only when mixing is strong (Fig. 3G), otherwise, out-of-equilibrium behaviour must be accounted for (see also SI Appendix Section 3D, Fig. S7). Overall, this highlights the theoretical importance of subpopulations on the efficacy of exogenous mtDNA-based cellular therapies.

## Subpopulation structure can lead to an effective replicative advantage for dense mutants via stochastic survival of the densest

Recently, a mechanism for the clonal expansion of mtDNA deletions in muscle fibres has been proposed called *stochastic survival of the densest* (SSD) (37). In this mechanism, a mutant, even with no replicative advantage, spreads in a wave-like manner between neighbouring regions and reaches homoplasmy in each. Remarkably, this ‘effective’ replicative advantage manifests even when mutant mtDNA molecules are actively selected *against*. This mechanism occurs if the system satisfies three key conditions: a fully mutated cell has a higher copy number than a wild-type cell (mutant mtDNA molecules are ‘denser’: the cell has a higher carrying capacity for mutants); there are separated populations with migration between each of them; and the system is stochastic. Although previous examples assumed the populations were physically separated, we reasoned that SSD should also apply to subpopulation compartments even with no physical spatial structure. Given that a single cell has multiple subpopulations of mtDNA, with rates of migration between them, and our system is stochastic, SSD should give an effective replicative advantage to mutants of higher density within even a single cell. A schematic of SSD in a simplified regime is shown in Fig. 3H (note that though we illustrate a physical separation, the subpopulations could be physically intermixed).

To test this hypothesis, we edited the copy number control condition on the replication *λ_b_* to be as in Insalata et al. (37):

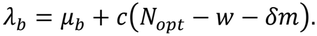

Here 0 < *δ* < 1 controls how dense the mutants are: a cell where a mutant has fixed will have average copy number *N_opt_* /*δ*, in comparison to *N_opt_* for a wild-type cell. Here, *w* and *m* represent the number of wild-type and mutant mtDNA in the *active and replicating pool* only (as opposed to total cellular copy number, as our previous models assume). That is, the cell tries to maintain an optimal number of replicative mtDNA, with control on the inactive subpopulation not encoded explicitly in the birth rate.

First, we initialised a cell with a parameterisation of moderate mixing with a mutant heteroplasmy of 0.5 (with the mutant spread uniformly throughout the subpopulations) and ran repeated simulations of these dynamics both with *δ* = 0.5 (dense mutants) and *δ* = 1 (wild-type density mutants). We further simulated the system with *δ* = 0.5 with *preferential elimination* of mutants, which we introduced by enforcing a 1.03-fold higher degradation rate on mutant mtDNA as compared to wild-type. We see that not only does the heteroplasmy of the dense mutants rise on average across all cells, but it rises even with preferential elimination (Fig. 3I). For the wild-type density mutants, the average heteroplasmy remains at 0.5, and decreases with preferential elimination, as we would expect under ordinary dynamics (Fig. 3I). We then took this same parameterisation, initialised the cell with only one mutant mtDNA in the active pool, repeatedly simulated, and computed the proportion of simulations in which the mutant fixes to homoplasmy for multiple *δ* values. We see that as mutants become denser, the probability of fixation increases, and increases beyond the null model even with preferential elimination (with degradation now set to be 1.05-fold higher) (Fig. 3J). For other posterior parameterisations, we found that SSD held to varying extents, and interestingly, generally increased with mixing (SI Appendix Section 3D, Fig. S7). Overall, this demonstrates that with subpopulations, (assuming copy number control does not occur for inactive mtDNA), SSD can produce an effective replicative advantage for mutant mtDNA molecules at a single-cell level, despite preferential elimination of mutants, as in Insalata et al. (37)

## Discussion

Substantial evidence for subpopulations of mtDNA has arisen from multiple complementary sources, including TFAM compaction levels (21–24), high-resolution imaging (2, 22), bulk (27, 28) and single cell (11) mutational data; however, their effect on the rate of heteroplasmy spread, and in turn health and ageing, has remained unexplored. Here, using a complementary blend of analytics and stochastic simulations, we see that the existence of subpopulations can have the effect of multiplying the coalescent rate 10-fold compared to what we would expect from a classical statistical genetics treatment. If this is the case, somatic mutations accumulate under neutral drift at a far higher rate than implied by a naïve estimation based on copy number and turnover alone, through a previously overlooked mechanism of subpopulation bottlenecking: bottlenecks arising from a low active mtDNA proportion or low intracellular mixing. These dynamics, which we model under the assumption that cellular proliferation and associated segregation occur on substantially longer timescales than mtDNA turnover, will govern, for example, mutations in post-mitotic cells, and the abundant somatic mutants which spread neutrally through ageing (12, 51, 53), including cryptic mutations (10, 11, 15) — a largely overlooked class of variants invisible in bulk sequencing but which accumulate with age in multiple cell types and species. In short, subpopulation dynamics represent a central factor in controlling the spread of a wide class of mutants, and altering their nature is thus a new control axis for limiting the accumulation of mutations.

Through our analytics, we found that the mechanisms by which subpopulations influence heteroplasmy drift are readily interpretable and given by the proportion of active mtDNA molecules, *f_a_*, and subcellular mixing, *m_q_*. In turn, this can be interpreted as the inactive pool buffering against somatic mutation buildup in the active pool (17, 54, 55), with its effectiveness increasing with mixing. If these active and inactive subpopulations are given by uncompacted and compacted mtDNA respectively, as some suggest (21–24), this would imply that mutations reach homoplasmy at a slower rate in cells with a smaller proportion of compacted mtDNA; i.e., those with a smaller TFAM-mtDNA ratio, or those whose compacted molecules readily become decompacted before degrading (i.e., higher levels of mixing). Diverse forms of evidence suggest that, indeed, ∼30% of mtDNA molecules are active/replicative/uncompacted (2, 21), and we see that the mixing rate is low. Since TFAM preferentially binds to oxidatively damaged mtDNA (56), preventing their replication (23), this creates a trade-off where higher levels of compaction will prevent oxidatively damaged mtDNA from spreading, but could result in mutants arising from replication errors to reach homoplasmy at a faster rate by shrinking *f_a_*. Indeed, reactive oxygen species primarily induce transversion mutations (57) which have been observed to be rare and accumulate (at most) slowly with age (11, 15, 27, 28), possibly due to them lying in this compacted, inactive pool; while transition mutations, resulting mainly from replication errors (58), dominate the somatic mutational landscape, and increase markedly with age (12, 51, 53). Our analysis therefore gives an essential axis to consider when studying the role of TFAM and how the cell has optimised for these trade-offs. More generally, due to these non-classical factors of mixing and subpopulation size, our work gives a means for how the coalescent rate may not uniquely track turnover rate and total copy number, potentially resulting in similar effective population sizes despite differing copy numbers, as has been observed by comparing multiple cell types (11).

TFAM, in fact, could have a further role in therapeutics. Emerging cellular therapies suggest transplanting exogenous mtDNA to counter the effects of a compromised native pool (34–36). Here, our out-of-equilibrium modelling indicates that exogenous mtDNA has a significantly higher probability of long-term cellular retention if it is added to the active subpopulation as opposed to the inactive. Considering that active mtDNA may correspond to uncompacted mtDNA, transplanting mitochondria with uncompacted mtDNA could be a way of achieving this goal. If, instead, or in addition, subpopulations of mtDNA exhibit spatial separation, with active mtDNA being closer to the nucleus (2, 59), higher retention may also be achieved by transplanting closer to this region. In this case, with subpopulations aligning with spatial structure, levels of spatial intracellular mixing, for example, microtubule transport of organelles (60), nucleoid trafficking (61), and fission-fusion events (62, 63), would be key factors in determining the efficacy of the inactive molecules to buffer against somatic mutational buildup. Alternatively, with subpopulations aligning with TFAM compaction levels, the levels of mixing would be given by speed at which compacted molecules uncompact comparative to the degradation rate. Therapies which seek to reduce levels of somatic mutational buildup may therefore wish to target and increase these levels of intracellular mixing. Subpopulation structure is thus a key factor to consider for the efficacy of mitochondrial therapies.

While the classical model has only two biologically relevant parameters, copy number and turnover, subpopulations are shaped by many parameters, from burstiness to subpopulation migration; a richer structure that, in turn, allows the cell to tune its level of bottlenecking.

Precedent for copy-number bottlenecking driving heteroplasmy variation already exists and has been explored in oocytes in the context of germline mutants (44, 45), with replicative subpopulation bottlenecks having been suggested in the same context (64), as well as turnover rate bottlenecks (46). Here, by leveraging stochastic simulations, we demonstrate that such bottlenecking effects could impact not just the germline but the whole of the somatic mutational landscape. We divide somatic bottlenecks into two classical subfactors and two subpopulation subfactors, showing that these can act in tandem, amplifying each of their effects to drive homoplasmy rates. Not all drivers need be active however: subpopulation factors alone can act in the absence of a copy-number or turnover rate change, silently accelerating mutation spread via a smaller active pool or lower levels of intracellular mixing, but can also provide us with an alternative axis for therapies to target if we wish to slow the spread of mutations. Alongside this, we found that SSD, which provides an explanation for the previously unclear mechanism of intercellular mtDNA deletion expansion (37), also applies at the intracellular level, with subpopulation structure serving to give an effective replicative advantage to dense mutants, such as mtDNA deletions, even when they are actively selected against. In short, we find that mtDNA subpopulation structure has wide-reaching and significant implications on the cellular mutational profile. A more detailed understanding of the variation in these subcellular parameters between cell types and over the cell’s lifespan, along with the extent of control the cell has on its subcellular parameters will be crucial in our understanding of mutational spread, cellular degeneration, ageing, and therapies that seek to control them.

## Materials and Methods Stochastic models

The three-population model was implemented in Python using the Gillespie algorithm (65) . As in Wolf et al. (2), the replication rate *λ_b_* was given functional form 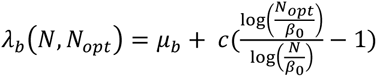 where *N_opt_* = *β*_0_ + *β*_1_*l* is the optimum copy number, linear in mitochondrial volume *l* (SI Appendix Section 1A). At equilibrium, *N* = *N_opt_*, and the replication rate reduces to *λ_b_* = *μ_b_*. The model consisted of 11 constant parameters: (*μ_b_*, *c*, *β*_0_, *β*_1_, *μ_d_*_,*r*_ , *μ_d_*_,*a*_, *μ_d_*_,*q*_, *μ_a_*, *μ_a_*^′^, *μ_r_*, *p*), and 10 degrees of freedom, due to the copy number control relation: 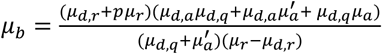, derived in SI Appendix Section 1A, necessary for the global replication rate to be balanced with the global degradation rate. The 2*n*-population model was only formulated analytically and not simulated (SI Appendix Section 1B).

## Analytics

Three-population equilibrium copy number control conditions and subpopulation proportions *f_r_*, *f_a_*, *f_q_* are derived in SI Appendix Section 1A, and some necessary analytics for the determination of the coalescent rate is derived for the 2*n*-population model in SI Appendix Section 1B. The general coalescent rate (Equation 3) is derived in SI Appendix Section 2A-2B, of which the three-population coalescent rate (Equation 1) is a special case (SI Appendix Section 2C), using a discrete-time Markov chain approximation and considering the limit as it approaches the continuous time process (29, 66). The backwards-in-time active subpopulation dwell proportion *π_a_* is derived using similar methods and is used to derive the subpopulation factors equation, Equation 5, in SI Appendix Section 2D. Fig. 2B was plotted assuming fixed *μ_turn_* (SI Appendix Section 2D.1), with parameters *p*, *μ_d_*_,*r*_, *μ_turn_*, *μ_r_* set to their posterior mean. All analytics were done with the assumption that models were in equilibrium, i.e., *N* = *N_opt_* and so *λ_b_* = *μ_b_*.

Truncated coalescent theory was used to determine analytic distributions of site frequency spectra, by inputting our analytic coalescent rate into the distributions derived by Green et al. (10)

## Approximate Bayesian Computation

The three-population model was fit to the 5-ethynyl-2’-deoxyuridine (EdU) mtDNA pulse-chase data performed on quiescent human fibroblast cells of Wolf et al. (2), using Approximate Bayesian Computation (ABC), a simulation-based inference technique. Summary statistics, acceptance rate threshold, and number of iterations were all taken as in Wolf et al., with more details, including parameter priors, posteriors, and validation posterior predictive plots given in SI Appendix Section 3A-3B.

## Bottlenecks

We first forward simulated a cell for 2 years with a low coalescent rate posterior parameterisation 2000 times, where each replication event introduces a mutation with probability 0.00066 (10, 39) and outputted the site frequency spectrum, assuming infinite sites (so that each mutation is unique). For the mid-life bottleneck, we repeated this process with four different parameter bottlenecks applied only between years 0. 6͘ − 1. 3͘, consisting of a parameterisation with the same classical but different subpopulation subfactors (see SI Appendix Section 3C), a parameterisation with increased *μ_a_*, one with a decreased *μ_a_*^′^, and one with both concurrently, respectively. We did not assume copy number control was maintained, rather, the control term in *λ_b_* automatically adjusts to enforce a new effective equilibrium *N_opt_* (SI Appendix Section 3C). The sequential bottlenecks used the same methodology as the mid-life bottlenecks, but the parameters were pulsed every 6 days for 2 days rather than only between years 0. 6͘ − 1. 3͘. Cells were taken with *N_opt_* = 500. We also applied and probed the effects of further bottlenecks for each of the other stochastic model parameters (SI Appendix Section 3C).

## Stochastic Survival of the Densest

SSD was implemented by setting *λ_b_* = *μ_b_* + *c*(*N_opt_* − *w* − *δm*), with *w*, *m* the number of wild-type and mutant molecules in the combined active-replicating subpopulations respectively. Simulations beginning from heteroplasmy 0.5 were initialised with *m* = *w* = *N_opt_*/(1 + *δ*), with *δ* = 0.5, and cells were simulated 1000 times before a mean and standard error was plotted (Fig. 3I). Each point in Fig. 3J represents the proportion of cells out of 10000 simulations that fixed, having been initialised with *m* = 1. We set *N_opt_* = 100(*f_a_* + *f_r_*) (i.e., global optimum copy number of 100) for all SSD simulations and increased the control strength to c=0.05 to ensure adequate copy number control (SI Appendix Section 3D). Preferential elimination was implemented by multiplying the degradation rate parameters *μ_d_*_,*r*_, *μ_d_*_,*a*_, *μ_d_*_,*q*_ by 1.03, in Fig. 3I, and 1.05 in Fig. 3J. Further simulations for other posterior parameters are given in SI Appendix Section 3D.

## Exogenous mtDNA

We forward simulated 10,000 cells for each posterior parameter, initialising the system with either 11 extra exogenous active molecules, 11 extra exogenous inactive molecules, 100 extra exogenous active molecules, or 100 extra exogenous inactive molecules, corresponding to initial heteroplasmies of 0.1 and 0.5, respectively. We record the proportion out of the 10,000 simulations that fix for each parameterisation. Like the SSD simulations, we set copy number control to be on the replicating and active molecules, with *N_opt_* = 100(*f_a_* + *f_r_*), *λ_b_* = *μ_b_* + *c*(*N_opt_* − *N*) (with *N*, *N_opt_* here denoting the combined active/replicating optimum and actual copy number respectively), and c = 0.05. For a discussion of these choices, and results for other posterior parameters, see SI Appendix Section 3D.

## Other simulations

Coalescent trees (Fig. 1D) were constructed by forward simulating the three-population model, tracking every event that occurred, then backwards propagating through this information to build a lineage tree. Site frequency spectra (Fig. 1E) were outputted by forward simulating a cell 2000 times, where each replication event introduces a mutation with probability 0.00066 (10, 39), for *N_opt_* = 900, with the infinite sites assumption.

## General statistics

All figures quoted of the form *a* ± *b* refer to the standard error.

## Code and data availability

All simulation code is available at https://github.com/Wendaroo/mtDNA-coalescent-dynamics.

## Acknowledgments

This work was supported by the Additional Funding Programme for Mathematical Sciences, delivered by EPSRC (EP/V521917/1) and the Heilbronn Institute for Mathematical Research.

N.S.J. and P.F.C are funded by Leverhulme (RPG-2018-408) and the Wellcome Collaborative Award (224486/Z/21/Z).

## Author Contributions

E.M. performed analytics, simulations, statistical analyses, made the figures, and wrote the manuscript, with feedback from N.S.J., P.F.C., and D.M.W. This work was supervised and funded by N.S.J and P.F.C.

## Classification

Biological Sciences: Population Biology; Physical Sciences: Applied Mathematics

