## Supplementary material for "Mitochondrial DNA subpopulation dynamics shape the cellular mutational landscape": SI Appendix

**Nick S. Jones**
**E-mail: nick.jones@imperial.ac.uk**


##### This PDF file includes:

- Supporting text
- Figs. S1 to S7
- Table S1
- SI References

### Supporting Information Text

#### Contents



**1 Stochastic Models** **2**
- A The Three-Population Model 2
- B The $2n$-Population Model 4
  - B.1 Models in the literature 4

**2 Coalescent Properties** **5**
- A Two Markov chains 5
  - A.1 The single-lineage migration Markov chain 5
  - A.2 The dual-lineage Markov chain 6
- B The coalescent and fixation rate 7
- C Within the three-population model 9
- D Controlling the coalescent rate 11
  - D.1 Preferential replication and the replicating subpopulation 11
  - D.2 The fixation probability 12

**3 Simulations, Parameter Pulses and SSD** **12**
- A Approximate Bayesian Computation 12
- B Parameter-coalescent correlations 14
- C Parameter pulses 14
- D Exogenous mtDNA, Stochastic Survival of the Densest, and mixing 15



#### 1. Stochastic Models

**A. The Three-Population Model.** Our model is a mild generalisation of the model in Wolf et al. (1), and is displayed diagrammatically in Fig. 1A. The model is split into subpopulations $\mathcal{N}_r$, representing molecules which are actively replicating, $\mathcal{N}_a$, representing ‘active’ molecules which are able to replicate, and $\mathcal{N}_q$, representing ‘quiescent/inactive’ molecules, unable to replicate. We denote the copy number, and a member of, subpopulation $\mathcal{N}_\alpha$ by $N_\alpha$, and $n_\alpha$, respectively, for $\alpha = r, a, q$. Movements between subpopulations are given by Poisson processes, which modulate the following events:

$$
\begin{aligned}
& n_a \xrightarrow{\lambda_b} n_r \text{ (replication initiation/birth)} \\
& n_a \xrightarrow{\mu_a} n_q \text{ (inactivation)} \\
& n_a \xrightarrow{\mu_{d,a}} \phi \text{ (active degradation)} \\
& n_q \xrightarrow{\mu'_a} n_a \text{ (activation)} \\
& n_q \xrightarrow{\mu_{d,q}} \phi \text{ (inactive degradation)} \\
& n_r \xrightarrow{p\mu_r} 2n_a \text{ (non-preferential replication)} \\
& n_r \xrightarrow{(1-p)\mu_r} n_a + n_r \text{ (preferential replication)} \\
& n_r \xrightarrow{\mu_{d,r}} \phi \text{ (replicating degradation)}
\end{aligned}
\tag*{[1]}
$$

Here, every Poisson rate represents a per-capita rate, is non-negative, and $1 - p$, where $0 < p \leq 1$, is the probability that once a molecule finishes replicating, one of its daughters is immediately chosen to replicate again (preferential replication, see Wolf et al. (1)). All Poisson rates here are constant other than the birth rate $\lambda_b$, which must vary in order to maintain copy number control (when the copy number is too low, $\lambda_b$ will increase to compensate, and vice-versa). For replication initiation, we use functional form:

$$
\lambda_b(N) = \mu_b + c \left( \frac{\log(N_{opt}/\beta_0)}{\log(N/\beta_0)} - 1 \right),
\tag*{[2]}
$$

where $N_{opt} = \beta_0 + \beta_1 l, N, c, \mu_b$ is the optimal copy number (linear in mitochondrial volume $l$), true copy number, control strength, and the equilibrium birth rate, respectively. For our purposes, a simpler birth rate function such as $\lambda_b = \mu_b + c(N_{opt} - N)$ would suffice, however, we choose the more complex form on the grounds of the model selection performed by Wolf et al (1). In practice, when simulating such a model, we set the birth rate to be $\max(0, \lambda_b)$, to ensure the birth rate does not become negative.

With this, we compute the equilibrium constraint of this new model, as well as the subpopulation sizes. Both of these quantities are needed when calculating the coalescent properties of this model. For this, and for the remainder of the analytics derived, we assume that the copy number is approximately constant through time, and equal to the optimum copy number, $N = N_{opt}$, and consequently that $\lambda_b = \mu_b$. In reality, simulating this stochastic system will cause $N$ to fluctuate about $N_{opt}$ and $\lambda_b$ to fluctuate about $\mu_b$. Despite this, since the long term average of $N$ is precisely $N_{opt}$, and the control strength $c$ is large enough so that the fluctuations are not large comparative to $N_{opt}$, we find that the analytics we derive agree well with simulations (see Fig. 2E).

Enforcing constant subpopulation sizes by considering flux balance grants us three equations:

$$
\begin{aligned}
&(\mu_{d,q} + \mu_a')N_q = \mu_a N_a \\
&(\mu_{d,a} + \mu_b + \mu_a)N_a = (2p\mu_r + (1-p)\mu_r)N_r + \mu_a' N_q \\
&(\mu_{d,r} + p\mu_r)N_r = \mu_b N_a
\end{aligned}
\tag*{[3]}
$$

Combining to eliminate $N_r, N_a, N_q$ dependence:

$$
\begin{aligned}
&\mu_{d,a} + \mu_b + \mu_a = \frac{(1+p)\mu_r\mu_b}{\mu_{d,r} + p\mu_r} + \frac{\mu_a'\mu_a}{\mu_{d,q} + \mu_a'} \\
\implies &\mu_b(1 - \frac{(1+p)\mu_r}{\mu_{d,r} + p\mu_r}) = \frac{\mu_a\mu_a'}{\mu_{d,q} + \mu_a'} - \mu_{d,a} - \mu_a \\
\implies &\mu_b = \frac{(\mu_{d,r} + p\mu_r)[\mu_a\mu_a' - (\mu_{d,a} + \mu_a)(\mu_{d,q} + \mu_a')]}{(\mu_{d,q} + \mu_a')[(\mu_{d,r} + p\mu_r) - (1+p)\mu_r]} \\
\implies &\mu_b = \frac{(\mu_{d,r} + p\mu_r)(\mu_{d,a}\mu_{d,q} + \mu_{d,a}\mu_a' + \mu_{d,q}\mu_a)}{(\mu_{d,q} + \mu_a')(\mu_r - \mu_{d,r})}.
\end{aligned}
\tag*{[4]}
$$

This copy number control condition is necessary for a constant total population size. Note in particular that we must have $\mu_r > \mu_{d,r}$ (per-capita replication must exceed per-capita degradation on the replicating population), and one of $\mu_{d,q}, \mu_a'$ being non-zero (either there is degradation on the inactive population, or there is a rate of movement from inactive to active where the molecules may then degrade) for it to be possible to maintain copy number control. Defining $f_r := N_r/N, f_a := N_a/N, f_q := N_q/N$ to be the subpopulation proportions, we compute the relative subpopulation sizes:

$$
\begin{aligned}
f_r : f_a : f_q &= N_r : N_a : N_q \\
&= N_r : \frac{\mu_{d,r} + p\mu_r}{\mu_b} N_r : \frac{\mu_a}{\mu_{d,q} + \mu_a'} N_a \\
&= 1 : \frac{\mu_{d,r} + p\mu_r}{\mu_b} : \frac{\mu_a}{\mu_{d,q} + \mu_a'} \frac{\mu_{d,r} + p\mu_r}{\mu_b} \\
&= \frac{\mu_b}{\mu_{d,r} + p\mu_r} : 1 : \frac{\mu_a}{\mu_{d,q} + \mu_a'}.
\end{aligned}
\tag*{[5]}
$$

If this model truly maintains copy number control, we should have the global replication flux $N_r\mu_r$ exactly balanced with the global degradation flux $\mu_{d,r}N_r + \mu_{d,a}N_a + \mu_{d,q}N_q$. As a sanity check, we ensure that this is the case:

$$
\begin{aligned}
\mu_{d,r}N_r + \mu_{d,a}N_a + \mu_{d,q}N_q &= N_r(\mu_{d,r} + \mu_{d,a}\frac{N_a}{N_r} + \mu_{d,q}\frac{N_q}{N_r}) \\
&= N_r \left( \mu_{d,r} + \frac{\mu_{d,a}(\mu_{d,r} + p\mu_r)}{\mu_b} + \frac{\mu_{d,q}\mu_a(\mu_{d,r} + p\mu_r)}{\mu_b(\mu_{d,q} + \mu_a')} \right) \text{using (Equation 5)} \\
&= N_r \left( \mu_{d,r} + [\mu_{d,a}(\mu_{d,q} + \mu_a') + \mu_{d,q}\mu_a] \frac{\mu_r - \mu_{d,r}}{\mu_{d,a}\mu_{d,q} + \mu_{d,a}\mu_a' + \mu_{d,q}\mu_a} \right) \text{using (Equation 4)} \\
&= N_r(\mu_{d,r} + (\mu_r - \mu_{d,r})) \\
&= \mu_r N_r,
\end{aligned}
\tag*{[6]}
$$

as expected. Given Equation 6, we define the (global) *turnover rate* by:

$$
\mu_{turn} = \mu_r N_r,
$$

defined precisely as the global replication/degradation rate.

#### B. The $2n$-Population Model.

Although we mostly focus our attention on the three-population model, coalescent properties can be derived for a much more general class of models. We thus consider a $2n$-population model, compactly represented in Fig. 1F, and fully represented in Fig. S1. The three-population model will prove to be a special case of this model. In this model, there are $n$ active populations, labelled by $\mathcal{N}_a^i$, for $i = 1, ..., n$, and $n$ replicating populations, labelled by $\mathcal{N}_r^i$, for $i = 1, ..., n$. Each block of $\mathcal{N}_a^i$ and $\mathcal{N}_r^i$ acts analogously to the active and replicating subpopulations of the three-population model, respectively. That is, there is a rate of birth $\lambda_b^i$ (with underlying parameters $\mu_b^i, c^i, \beta_0^i$) from $\mathcal{N}_a^i$ to $\mathcal{N}_r^i$, a rate of preferential replication $(1 - p^i)\mu_r^i$, non-preferential replication $p^i \mu_r^i$, both acting on $\mathcal{N}_r^i$, and degradation rates $\mu_{d,a}^i$, $\mu_{d,r}^i$ acting on $\mathcal{N}_a^i$, $\mathcal{N}_r^i$ respectively. Along with this, there are migration rates $m_{ij}$ from subpopulation $\mathcal{N}_a^i$ to $\mathcal{N}_a^j$. Notably, replicating molecules cannot move between blocks (though they can die and replicate), and active molecules cannot replicate (though they can migrate between blocks, die, and become replicative). This models a cell with $n$ subpopulations of mtDNA, in which each can replicate and degrade at different rates, with different preferential replication properties, and rates of movement between the subpopulations, providing a general framework on which to compute our coalescent dynamics.

It is important to note that any ‘active’ subpopulation $\mathcal{N}_a^i$ can be made inactive by switching off replication initiation on that subpopulation, i.e., setting $\lambda_b = 0$ (achieved by setting $\mu_b^i = c^i = 0$). This would create a quiescent $i$’th block, where molecules can migrate into and out of it, and degrade from it, but not replicate within it. It follows that the three-population model is a special case of this model, with two blocks $n = 2$, with the first block being a usual active block (including the replicating state), and the second being quiescent ($\lambda_b^{i=2} = 0$). Migration between the quiescent and active blocks are set to the parameters $\mu_a, \mu_a'$, which, translating to the notation of the $2n-$population model, yields $m_{12} = \mu_a, m_{21} = \mu_a'$. More concretely, labelling an element of $\mathcal{N}_\alpha^i$ by $n_\alpha^i$, the events of the $2n$-population model can be categorised by, for $i, j = 1, \cdots, n$:

$$
\begin{aligned}
& n_a^i \xrightarrow{\lambda_b^i} n_r^i \text{ (replication initiation)} \\
& n_a^i \xrightarrow{\mu_{d,a}^i} \phi \text{ (active degradation)} \\
& n_r^i \xrightarrow{p^i \mu_r^i} 2n_a^i \text{ (non-preferential replication)} \\
& n_r^i \xrightarrow{(1-p^i)\mu_r^i} n_a^i + n_r^i \text{ (preferential replication)} \\
& n_r^i \xrightarrow{\mu_{d,r}^i} \phi \text{ (replicating degradation)} \\
& n_a^i \xrightarrow{m_{ij}} n_a^j \text{ (migration).}
\end{aligned}
\tag*{[7]}
$$

An analogous form of detailed balance (Equation 4) must hold in the $2n$-population model as it did in the three-population model, but we do not attempt to derive its form here. We can, however, derive a relationship between $N_r^i$ and $N_a^i$ (the subpopulation sizes of $\mathcal{N}_r^i, \mathcal{N}_a^i$, respectively) which we will use in our derivation of the coalescent properties. For this, we look at detailed balance of the subpopulation $\mathcal{N}_r^i$ specifically, balancing the flux out of the subpopulation from non-preferential replication and degradation with the flux into the subpopulation from birth. We get the following:

$$
\begin{aligned}
& N_r^i (p^i \mu_r^i + \mu_{d,r}^i) = N_a^i \mu_b^i \\
\implies & \frac{f_r^i}{f_a^i} = \frac{N_r^i}{N_a^i} = \frac{\mu_b^i}{p^i \mu_r^i + \mu_{d,r}^i},
\end{aligned}
\tag*{[8]}
$$

where $f_\alpha^i = N_\alpha^i / N$ is the subpopulation proportion. Finally, in the $2n$-population model, the global turnover rate is given by:

$$
\mu_{turn} = \sum_{i=1}^{n} \mu_r^i N_r^i, \tag*{[9]}
$$

and so we make the natural definition:

$$
\mu_{turn}^i := \mu_r^i N_r^i, \tag*{[10]}
$$

interpreted as the turnover rate of the $i$th block.

##### *B.1. Models in the literature.*

Many of the prominent models that appear in the literature can be considered sub-models of the $2n-$population model defined here. The model of Wolf et al.(1) is a special case of our three-population model with $\mu_{d,r} = \mu_{d,a} = \mu_a' = 0$. Brüser et al. posit a two population model, with a ‘fast’ and ‘slow’ population (2). This can be considered to be a case of the $2n-$population model with two blocks ($n = 2$), with one of the blocks having a much higher replication and degradation rate than the other $\lambda_b^{n=1} >> \lambda_b^{n=2}, \mu_{d,a}^{n=1} >> \mu_{d,a}^{n=2}$. One can remove preferential degradation and incorporate instantaneous replication, as in Brüser et al.’s model, by setting $p = 1$ and $\mu_r \to \infty$. Models that have not been quantified mathematically, such as Cote-L’Heureu et al.’s ‘stem-worker’ model (3, 4), may also be quantified within the

$2n-$population framework, for instance with a model like Wolf et al.'s but with a further $p = 1$. Single population models (5) are simply a single block of the $2n-$population model, with $\mu_r \to \infty$ (instantaneous replication) to remove the replicating subpopulation, if desired. More complex subpopulation structure, such as those that potentially exist within neurons (6), can be modelled in the $2n-$population model framework with a larger value of $n$. Chains of demes, as in muscle fibres (7) can be constructed using an appropriate choice of migration rates $m_{ij}$. Out-of-equilibrium models, like that of Zhang et al.(8), is also a sub-model, as long as we do not enforce the copy number control Equation 4. The coalescent properties of the following section, however, apply only to models within equilibrium, therefore, these models will not fall under this framework. Similarly, the coalescent properties of any proliferative cell will not be captured by the derivations of the next section. Overall, focussing our attention to the coalescent properties of the $2n-$population model will give us a general idea of how mutations spread in a wealth of mtDNA models, and, although we analyse these properties mainly within our three-population model specifically, apply to a variety of possible mtDNA dynamics. Finally, when we choose a particular model to fit to data to obtain parameter posteriors (Section 3), we select the simplest model that encapsulates the insights drawn from the majority of the models seen in the literature, i.e., the three-population model.

#### 2. Coalescent Properties

**A. Two Markov chains.** Before we derive the coalescent properties of the $2n-$population model, we define two Markov chains based on the backwards-in-time dynamics of this model.

***A.1. The single-lineage migration Markov chain.*** Consider a single lineage tracked backwards in time in the $2n-$population model. We approximate its backwards-in-time dynamics by considering the state it moves to in some short backward-in-time increment $\delta t$. We assume this time increment is small enough so that terms in $\delta t^2$ can be neglected. Index by $i_\alpha$, for $\alpha = a, r, i = 1, ..., n$ the state where the lineage is in subpopulation $\mathcal{N}_\alpha^i$. First, note that the probability that more than one event occurs to the lineage in time $\delta t$ (for instance, a migration event followed by a replication termination event) is of order $O(\delta t^2)$, and can thus be neglected. Next, given an mtDNA, it can be seen that the probability of an event occurring to this molecule backwards in time will be the forward in time rate scaled appropriately by the subpopulation proportions. For instance, the global rate of forward-in-time migration from $\mathcal{N}_a^i$ to $\mathcal{N}_a^j$ is $N_a^i m_{ij}$. In time $\delta t$, the probability that such an event occurs is thus $N_a^i m_{ij} \delta t$. Now, given a specific molecule in $\mathcal{N}_a^j$, the probability that this particular lineage was the one that underwent this event will be the above probability divided by the subpopulation size $N_a^j$. Thus, the probability of backwards in time migration from $\mathcal{N}_a^j$ to $\mathcal{N}_a^i$ in time period $\delta t$ for a particular lineage is $\frac{N_a^i}{N_a^j} m_{ij} \delta t = \frac{f_a^i}{f_a^j} m_{ij} \delta t$. We can use a similar logic for the replication and birth events (note that death doesn't happen backwards in time) to obtain the following transition matrix $P$:

$$
\begin{aligned}
P(j_a \to i_a) &= \frac{f_a^i}{f_a^j} m_{ij} \delta t \\
P(i_a \to i_r) &= \frac{f_r^i}{f_a^i} (2p^i \mu_r^i + (1 - p^i) \mu_r^i) \delta t = \frac{f_r^i}{f_a^i} (1 + p^i) \mu_r^i \delta t \\
P(i_r \to i_a) &= \frac{f_a^i}{f_r^i} \mu_b^i \delta t.
\end{aligned}
\tag*{[11]}
$$

Enforcing the unitary constraint on $P$'s rows $P(i_\alpha \to i_\alpha) = 1 - \sum_{S \neq i_\alpha} P(i_\alpha \to S)$ fully specifies the transition matrix. Since this chain consists of a single lineage continually migrating between subpopulations, we will sometimes refer to it as the migration chain, or the single lineage chain.

With this chain, we derive a property of its stationary distribution, and its continuous-time limit. First, assume the migration matrix $(m_{ij})_{ij}$ and all other constants are sufficiently regular to allow for the existence of a unique stationary distribution (i.e., $P$ contains only one recurrent class). In practice, this assumption amounts to asserting that there are no subsets of the cell which act independently of each other without communicating - a reasonable biological assumption. In this case, let $\pi = (\pi_\alpha^i)_{\alpha=r,a;i=1,...,n}$ be the equilibrium distribution of the chain. By solving the $i_r$'th row of the eigenvector equation $\pi^T P = \pi^T$, we obtain:

$$
\begin{aligned}
&\pi_a^i P(i_a \to i_r) + \pi_r^i P(i_r \to i_r) = \pi_r^i \\
&\implies \pi_a^i \frac{f_r^i}{f_a^i} (1 + p^i) \mu_r^i \delta t + \pi_r^i (1 - \frac{f_a^i}{f_r^i} \mu_b^i \delta t) = \pi_r^i \\
&\implies \pi_a^i \frac{f_r^i}{f_a^i} (1 + p^i) \mu_r^i = \frac{f_a^i}{f_r^i} \mu_b^i \pi_r^i \\
&\implies \pi_r^i = \left( \frac{f_r^i}{f_a^i} \right)^2 \frac{(1 + p^i) \mu_r^i}{\mu_b^i} \pi_a^i
\end{aligned}
\tag*{[12]}
$$

and noting that $\frac{f_r^i}{f_a^i} = \frac{\mu_b^i}{\mu_{d,r}^i + p\mu_r^i}$ from Equation 8:

$$\pi_r^i = \frac{f_r^i}{f_a^i} \frac{(1 + p^i)\mu_r^i}{\mu_{d,r}^i + p^i \mu_r^i} \pi_a^i \tag{[13]}$$

Second, we write the continuous-time limit of this chain. Measuring time in units of $N$, we obtain the following continuous-time Markov chain as $N \to \infty$ (for $t > 0$):

$$\mathcal{P}(t) = \lim_{N \to \infty} P^{[Nt]} = \boldsymbol{\pi}, \tag{[14]}$$

where:

$$\boldsymbol{\pi} = \begin{bmatrix} -\pi^T- \\ -\pi^T- \\ \cdots \\ -\pi^T- \end{bmatrix} \tag{[15]}$$

is the stationary chain of $P$. Note that this limit exists since $P$ is certainly aperiodic (since a molecule in any state will have some probability of remaining in the same state in the $\delta t$ time increment).

***A.2. The dual-lineage Markov chain.*** In order to derive the coalescent properties, we must generalise the previous Markov chain to one which considers two lineages backwards-in-time rather than just one. To that end, track two lineages and once again consider the system backwards in time in discrete time increments $\delta t$ with terms in $\delta t^2$ neglected. Let state $i \in \{1, ..., n\}$ correspond to both lineages having coalesced in $\mathcal{N}_r^i$ (note that coalescence within $\mathcal{N}_a^i$ is not possible). We assume these states are absorbing, so that once a coalescence event occurs, the dynamics ‘conclude’ (there is no outflow from these states). For the non-coalesced states, we index by $(i_\alpha, j_\beta)$ the state in which lineage 1 is in subpopulation $\mathcal{N}_\alpha^i$, and lineage 2 is in subpopulation $\mathcal{N}_\beta^j$, and we order the single lineage coalesced states $i = 1, ..., n$ first, before the dual lineage states $(i_\alpha, j_\beta)$.

We compute the transition matrix $Q$ of this chain. Intuitively, ignoring coalescence events, this chain will behave identically to two single-lineage Markov chains running concurrently, or more formally, will behave according to the Cartesian product of the single-lineage Markov chain $P \otimes P$, where $(P \otimes P)((i_\alpha, j_\beta) \to (i'_{\alpha'}, j'_{\beta'})) := P(i_\alpha \to i'_{\alpha'})P(j_\beta \to j'_{\beta'})$. This matrix $P \otimes P$ will thus factor into the ‘lower-right’ block of the matrix $Q$. The ‘upper-left’ and ‘upper-right’ blocks are immediate; since a single-lineage state is absorbing, the upper-left block of $P$ will simply be the identity $I$, and the upper right will be the zero matrix.

Introducing coalescence events involves including events which move dual-lineage states $(i_\alpha, i_\beta)$ (note that you must be in the same subpopulation block $i$ to coalesce) to single-lineage, coalesced states $i$. This will thus constitute the ‘lower-left’ block of the matrix $Q$, and, in order to maintain rows that sum to unity, will also necessitate adding a diagonal matrix to the lower-right block. To make these coalescent rates explicit, we follow a similar logic as in the single-lineage Markov chain. Suppose that both lineages are in $\mathcal{N}_a^i$. Then the probability that they coalesce is the probability that a non-preferential replication event occurs ($p^i \mu_r^i N_r^i \delta t$) multiplied by the probability that both of these lineages are chosen $\frac{2}{N_a^i} \frac{1}{N_a^i - 1} \approx \frac{2}{(N_a^i)^2}$, giving $p^i \mu_r^i N_r^i \delta t \frac{2}{(N_a^i)^2} = \frac{2p^i \mu_r^i}{N_a^i} \frac{f_r^i}{f_a^i} \delta t$. Similarly, if one lineage is in $\mathcal{N}_a^i$ and the other is in $\mathcal{N}_r^i$, then coalescence occurs if a preferential-replication event occurs, giving a coalescence rate of $(1 - p^i)\mu_r^i N_r^i \frac{1}{N_a^i N_r^i} \delta t = \frac{(1 - p^i)\mu_r^i}{N_a^i} \delta t$. Note that, like in the single-lineage chain, two events occurring (for instance, a migration followed by a coalescence) in the same time increment has probability of order $O(\delta t^2)$, and is thus neglected from this block.

We can now fully specify the matrix $Q$:

$$Q(N) = \begin{bmatrix} I_{n \times n} & 0 \\ C/N & P \otimes P + D/N \end{bmatrix}, \tag{[16]}$$

where $C$ captures the coalescence events (with their dependence on $N$ removed, and is defined by:

$$\begin{aligned} C((i_a, i_a) \to i) &= \frac{2p^i \mu_r^i f_r^i}{(f_a^i)^2} \delta t \\ C((i_a, i_r) \to i) = C((i_r, i_a) \to i) &= \frac{(1 - p^i)\mu_r^i}{f_a^i} \delta t. \end{aligned} \tag{[17]}$$

$P$ defines individual lineage movements, defined by Equations 11, and with Cartesian product $(P \otimes P)((i_\alpha, j_\beta) \to (i'_{\alpha'}, j'_{\beta'})) := P(i_\alpha \to i'_{\alpha'})P(j_\beta \to j'_{\beta'})$ specifying that both chains independently migrate according to $P$. Finally, $D$ is a diagonal matrix, necessary due to the inclusion of $C$, to keep the row sums equal to 1.

In order to derive the continuous time limit, it is crucial to observe that the single-lineage migration portion of this chain, $P \otimes P$, is of order $O(1)$, while the coalescence portion of the chain, $C/N$ and $D/N$, are of order $O(1/N)$. The coalescence events are therefore ‘slow’, while the migration events are ‘fast’. We can therefore use the results of Möhle (9), following a similar derivation as Wakelely (10). We separate the matrix into its slow and fast components:

$$Q(N) = \begin{bmatrix} I & 0 \\ C/N & P \otimes P + D/N \end{bmatrix} = \begin{bmatrix} I & 0 \\ 0 & P \otimes P \end{bmatrix} + \frac{1}{N} \begin{bmatrix} 0 & 0 \\ C & D \end{bmatrix} =: Q_M + Q_C/N, \tag{[18]}$$

where $Q_M, Q_C$ denote the fast migration and slow coalescent components of $Q$, respectively, and define

$$\mathcal{Q}_M := \lim_{r \to \infty} Q_M^r = \begin{bmatrix} I & 0 \\ 0 & \lim_{r \to \infty} (P \otimes P)^r \end{bmatrix} = \begin{bmatrix} I & 0 \\ 0 & \lim_{r \to \infty} P^r \otimes P^r \end{bmatrix} = \begin{bmatrix} I & 0 \\ 0 & \boldsymbol{\pi} \otimes \boldsymbol{\pi} \end{bmatrix}. \tag{[19]}$$

Then, measuring time in units of $N$, the above Markov process converges to the continuous-time process (see Möhle (9)) $\mathcal{Q}(t)$:

$$\mathcal{Q}(t) := \lim_{N \to \infty} Q(N)^{[Nt]} = \mathcal{Q}_M e^{t\mathcal{G}}, \tag{[20]}$$

with rate $\mathcal{G} = \mathcal{Q}_M Q_C \mathcal{Q}_M$. The migration dynamics are thus fully specified by their equilibrium in the limit, given that they are faster than the coalescent dynamics.

#### B. The coalescent and fixation rate.

**Theorem 1.** *In the limit as $N \to \infty$, the rate of coalescence between two lineages in the $2n$-population model is given by:*

$$\mu_{coal} = \sum_i \frac{2\mu^i_{turn}}{N^2} \left( \frac{\pi^i_a}{f^i_a} \right)^2 \left( \frac{p^i \mu^i_{d,r} + \mu^i_r}{\mu^i_{d,r} + p^i \mu^i_r} \right) \tag{[21]}$$

*Proof.* With the machinery of the continuous-time dual-lineage Markov chain established, we can compute the rate of movement from an arbitrary dual-lineage state $S = (i_\alpha, j_\beta)$ to single-lineage state $i$ (i.e, a coalescence event within the $i$th block of the $2n$-population model) by computing the matrix element:

$$\mathcal{G}(S \to i) = \sum_{S_1} \sum_{S_2} \mathcal{Q}_M(S \to S_1) Q_C(S_1 \to S_2) \mathcal{Q}_M(S_2 \to i) = \sum_{S_1} \mathcal{Q}_M(S \to S_1) Q_C(S_1 \to i), \tag{[22]}$$

where the second equality follows from $\mathcal{Q}_M(S_2 \to i) = \mathbb{1}[S_2 = i]$, i.e., the migration portion of the continuous chain can only enter a coalesced state if it was already in that state. $Q_C(S_1 \to i)$ is only non-zero for the events $Q_C((i_a, i_a) \to i), Q_C((i_a, i_r) \to i) = Q_C((i_r, i_a) \to i)$, since the two lineages must either both be in $\mathcal{N}^i_a$, or one in each of $\mathcal{N}^i_a, \mathcal{N}^i_r$ to coalesce in $\mathcal{N}^i_r$. For these events, the migration process elements are given by $\mathcal{Q}_M(S \to (i_a, i_a)) = (\boldsymbol{\pi} \otimes \boldsymbol{\pi})(S \to (i_a, i_a)) = (\pi^i_a)^2$, and similarly $\mathcal{Q}_M(S \to (i_a, i_r)) = \pi^i_a \pi^i_r$, i.e., the equilibrium probabilities of each lineage being in those respective states. We gain the intuitive result:

$$\mathcal{G}(S \to i) = (\pi^i_a)^2 Q_C((i_a, i_a) \to i) + 2\pi^i_a \pi^i_r Q_C((i_a, i_r) \to i), \tag{[23]}$$

that is, the rate of coalescence in sub-block $\mathcal{N}^i_r$ is precisely the sum over the probability of both lineages being in a state where they are able coalesce, multiplied by the probability of coalescing. Note also that this value is independent of $S$: migration occurs so quickly in the limit of large $N$ that the coalescence rate is the same from any state. Substituting for the coalescent matrix $Q_C$ gives us:

$$\mathcal{G}(S \to i) = (\pi^i_a)^2 2p^i \mu^i_r \frac{f^i_r}{(f^i_a)^2} \delta t + 2\pi^i_a \pi^i_r \frac{(1 - p^i)\mu^i_r}{f^i_a} \delta t. \tag{[24]}$$

and substituting Equation 13 to eliminate $\pi^i_r$:

$$\begin{aligned} \mathcal{G}(S \to i) &= (\pi^i_a)^2 2p^i \mu^i_r \frac{f^i_r}{(f^i_a)^2} \delta t + 2\pi^i_a \frac{f^i_r}{f^i_a} \frac{(1 + p^i)\mu^i_r}{\mu^i_{d,r} + p^i \mu^i_r} \pi^i_a \frac{(1 - p^i)\mu^i_r}{f^i_a} \delta t \\ &= \frac{f^i_r \mu^i_r (\pi^i_a)^2 \delta t}{(f^i_a)^2} [(2p^i + 2\frac{\mu^i_r}{\mu^i_{d,r} + p^i \mu^i_r} (1 - (p^i)^2)] \\ &= 2f^i_r \mu^i_r \cdot \left( \frac{\pi^i_a}{f^i_a} \right)^2 \left( \frac{p^i \mu^i_{d,r} + \mu^i_r}{\mu^i_{d,r} + p^i \mu^i_r} \right) \delta t. \end{aligned} \tag{[25]}$$

Recall that this is scaled in units of $N$, and is the rate over a small time increment $\delta t$. Scaling back to usual, and for a unit time interval, we obtain the following coalescence rate within the $i$th block:

$$\mu^i_{coal} = 2f^i_r\mu^i_r \cdot \left(\frac{\pi^i_a}{f^i_a}\right)^2 \left(\frac{p^i\mu^i_{d,r} + \mu^i_r}{\mu^i_{d,r} + p^i\mu^i_r}\right)\frac{1}{N} = 2\mu^i_{turn} \cdot \left(\frac{\pi^i_a}{f^i_a}\right)^2 \left(\frac{p^i\mu^i_{d,r} + \mu^i_r}{\mu^i_{d,r} + p^i\mu^i_r}\right)\frac{1}{N^2}$$

where we recall that $\mu^i_{turn} = Nf^i_r\mu^i_r$ is the global turnover rate of the $i$th subpopulation. The above expression is the coalescent rate in the $i$th block, and so the overall coalescent rate is given by:

$$\mu_{coal} = \sum_i \frac{2\mu^i_{turn}}{N^2}\left(\frac{\pi^i_a}{f^i_a}\right)^2 \left(\frac{p^i\mu^i_{d,r} + \mu^i_r}{\mu^i_{d,r} + p^i\mu^i_r}\right) \qquad [26]$$

□

This is therefore the sum of the coalescent rates of each of the $n$ replicating and non-replicating blocks. To obtain the rate of coalescence of $k$ lineages into $k-1$, since any pair of lineages will coalesce at rate $\mu_{coal}$, it will follow that this rate will be $\binom{k}{2}\mu_{coal}$, where $\binom{i}{j} = \frac{i!}{i!(i-j)!}$ is the binomial coefficient. The proof of this is extremely similar to the proof of the two-lineage case, and so we only sketch it here:

**Theorem 2.** *In the limit as $N \to \infty$, for fixed $k$, the rate of coalescence from $k$ lineages to $k-1$ lineages in the $2n$-population model is given by:*

$$\mu_{coal;k} = \binom{k}{2}\mu_{coal}, \qquad [27]$$

*where $\mu_{coal}$ is the rate of coalescence between two lineages.*

*Proof.* (Sketch) Define the discrete $k$ lineage backwards-in-time Markov chain in the same way as the discrete dual-lineage chain (Section A.2). In this chain, in a single time unit $\delta t$, either a single lineage will migrate, according to the matrix $P$ (Equation 11), or two lineages will coalesce, according to the matrix $C/N$ (17). Let $K \equiv K(N)$ be the transition matrix defined by this process. In the same way we did for the dual-lineage chain, we may separate the time scales between the migration process and the coalescent process, and take the appropriate time limit to obtain a continuous time process:

$$\mathcal{K} = \lim_{N\to\infty} K(N)^{[Nt]} = \mathcal{K}_M e^{t\mathcal{G}_k},$$

for matrices $\mathcal{K}_M, \mathcal{G}_k$ analogous to $\mathcal{Q}_M, \mathcal{G}$ (Section A.2) Let $(i; j, l)$ index the state where lineages $j, l$ coalesce in subpopulation $\mathcal{N}^i_r$. Then since any two lineages act according to the dual-lineage chain (they are not independent, but have equal pairwise hazards), it follows that the rate of coalescence of these lineages from any state $S$ is given by:

$$\mathcal{G}_k(S \to (i; j, l)) = \mathcal{G}(S \to i),$$

where $\mathcal{G}(S \to i)$ is the coalescent rate of the continuous time dual lineage chain into $\mathcal{N}^i_r$. We see that this rate is the same for all choices of lineages $j, l$, and so in general, the rate of coalescence into subpopulation $\mathcal{N}^i_r$ is given by:

$$\sum_{j<l} \mathcal{G}_k(S \to (i; j, l)) = \sum_{j<l} \mathcal{G}(S \to i) = \binom{k}{2}\mathcal{G}(S \to i).$$

With this, we need only substitute for $\mathcal{G}(S \to i)$, and follow the proof of Theorem 1 exactly to obtain the desired result. □

We will interpret the form of the coalescent rate in the next section. Before this, we derive the final result from the $2n-$population model: the mutant fixation probability.

**Theorem 3.** *Let a neutral mutant have a heteroplasmy $h^i_\alpha = M^i_\alpha/N^i_\alpha$ within subpopulation $\mathcal{N}^i_\alpha$, where $M^i_\alpha$ is the number of mutated molecules within this subpopulation, for each $i = 1, ..., n$, $\alpha = a, r$ of the 2n-population model, at time $t = 0$. In the limit as $N \to \infty$, the probability of fixation of this mutant is given by:*

$$p_{fix} = \sum_{\substack{i=1,...,n \\ \alpha=a,r}} \pi^i_\alpha h^i_\alpha \qquad [28]$$

*Proof.* Let $T_{fix}$ be a time large enough so that the descendant population at any time $T > T_{fix}$ all share one common ancestor at time $t = 0$. The probability of fixation can be rethought in the coalescent framework as the probability that the common ancestor at time $t = 0$ of the descendant pool ($t = T$) is a mutated molecule. Let $E_{fix}$ be the event that the ancestral lineage is indeed a mutated one, and let $E_{\mathcal{N}^i_\alpha}$ be the event that the ancestral lineage is in subpopulation $\mathcal{N}^i_\alpha$ (and it need not be mutated). Then, we may condition and sum over the events where the ancestral lineage is located in each of the subpopulations:

$$
\begin{aligned}
p_{fix} &= \mathbb{P}(E_{fix}) \\
&= \sum_{\substack{i=1,\ldots,n \\ \alpha=a,r}} \mathbb{P}(E_{fix}|E_{\mathcal{N}_\alpha^i})\mathbb{P}(E_{\mathcal{N}_\alpha^i}).
\end{aligned}
\tag*{[29]}
$$

Within a subpopulation, lineages are interchangeable. Thus, if we condition on our ancestral lineage being in a specific subpopulation, the probability that lineage is a mutated one is precisely the proportion of lineages in that subpopulation that are mutated, i.e., the heteroplasmy. We thus obtain $\mathbb{P}(E_{fix}|E_{\mathcal{N}_\alpha^i}) = h_\alpha^i$. To obtain $\mathbb{P}(E_{\mathcal{N}_\alpha^i})$, we need only consider the lineage of one of the descendants, as every lineage will coalesce into the same lineage by time $T_{fix} < T$ (now tracking backwards in time).

We thus consider the continuous-time single-lineage Markov chain (Section A.1), defined by stochastic matrix $\mathcal{P}(t) = \boldsymbol{\pi}$. At any time $t$, for any initial condition $v$, the state of this Markov process is given by $v^T\boldsymbol{\pi} = \pi$, the stationary distribution of the discrete-time single lineage Markov chain $P$. Then, in particular, the probability that our lineage is in subpopulation $\mathcal{N}_\alpha^i$ after time $T_{fix}$ is $\pi_\alpha^i$. Thus, $\mathbb{P}(E_{\mathcal{N}_\alpha^i}) = \pi_\alpha^i$, yielding us with:

$$
p_{fix} = \sum_{\substack{i=1,\ldots,n \\ \alpha=a,r}} \pi_\alpha^i h_\alpha^i
$$

□

**C. Within the three-population model.** The three-population model is a special case of the $2n-$population model with two blocks, the second being non-replicative (by setting $\lambda_b^{i=2} = 0$), and with migration parameters $m_{12} = \mu_a, m_{21} = \mu_a'$. The turnover rate of this latter block is therefore zero, $\mu_{turn}^{i=2} = 0$, and the rate of coalescence reduces to:

$$
\mu_{coal} = \frac{2\mu_{turn}}{N^2} \left(\frac{\pi_a}{f_a}\right)^2 \left(\frac{p\mu_{d,r} + \mu_r}{\mu_{d,r} + p\mu_r}\right),
\tag*{[30]}
$$

where we have changed notation to match the three-population model notation by dropping the superscript $i = 1$. We see that the rate can be broken down into three parts:

- $\mathcal{F}_c := \frac{2\mu_{turn}}{N^2}$ (classical factor)
- $\mathcal{F}_s := \frac{\pi_a}{f_a}$ (subpopulation dynamics factor)
- $\mathcal{F}_p := \frac{p\mu_{d,r}+\mu_r}{\mu_{d,r}+p\mu_r}$ (bursting factor)

To see this distinction, note that if we remove preferential replication/bursting by setting $p = 1$, this bursting factor vanishes, and if we additionally removed the subpopulation structure by setting $f_a = 1$, $\pi_a = 1$, we reduce down to a standard Moran model coalescent with $\mu_{coal} = 2\mu_{turn}/N^2$. To interpret the subpopulation factor, it is instructive to absorb the $N^2$ into it, making it $\pi_a^2/N_a^2$. In a standard Moran model this factor would simply be $1/N^2$. Since we have a smaller replicative pool in our model, namely the active population with size $N_a$, it is natural that this factor should reduce to $1/N_a^2$. However, a lineage will not spend all of its time in the active population. Sometimes it will be inactive, for instance, and therefore prohibited from replicating. If we track two lineages, they must both be in the active pool $\mathcal{N}_a$ (at least, if there is no preferential replication, that is assuming $p = 1$) in order to be able to coalesce, and this will occur with probability $\pi_a^2$, hence giving us the factor $(\pi_a/N_a)^2$.

If $p \neq 1$, then there is preferential replication, and the two lineages need not both be in the active population to coalesce - one may be in the replicating. This changes the coalescent rate as there are now effectively two coalescent events occurring, one between active and active, and one between active and replicating. This necessitates a ‘correction factor’, given by the preferential replication factor. One should note that altering the value of $p$ leads to a non-trivial effect, as this will not only alter the preferential replication factor, but also alter the subpopulation sizes - taking the limit as $p \to 0$ for instance must be done with care (see Section D.1).

Before interpreting this further, we define the following *mixing parameters*, which will appear prominently:

**Definition 1.** *Define the mixing parameters to be:*

$$
\begin{aligned}
m_q &= \frac{\mu_a'}{\mu_{d,q} + \mu_a'} \text{ \textit{(inactive-active mixing parameter)}} \\
m_r &= \frac{(1 + p)\mu_r}{\mu_{d,r} + p\mu_r} \text{\textit{(replicating-active mixing parameter).}}
\end{aligned}
\tag*{[31]}
$$

As the name suggests, $m_q$ and $m_r$, in some sense, capture the level of mixing between the subpopulations. Focussing on $m_q$, we see that this is precisely the probability that an inactive molecule returns to the active subpopulation rather than degrading, or in other words, returns to a state where it is able to coalesce rather than degrading. Setting $p = 1$ for now to remove the obscuring effects of preferential replication, we see that $m_r$ reduces to $m_r = \frac{2\mu_r}{\mu_{d,r}+\mu_r}$. This, again, is the probability of a replicating molecule replicating and returning to the active pool rather than degrading (multiplied by a factor of 2, as there will be two molecules returning to the active pool post-replication). Weak levels of mixing from the replicating or inactive populations to the active population results in a lower proportion of time a lineage will spend in that subpopulation, and larger a subpopulation size will result in a longer time spent by the lineage in that subpopulation. These mixing parameters will be interpreted further within the context of the coalescent rate in the next subsection.

We do not attempt to derive a form for the stationary distribution $\pi_a$ in the $2n$-population model. In the three-population model, however, this derivation is necessary to untangle the effects of varying various parameters on the coalescent rate.

**Theorem 4.** *Consider the backwards-in-time lineage dynamics of a molecule in the three-population model. Let $\boldsymbol{\pi} = (\pi_r, \pi_a, \pi_q)$ be the stationary distribution of the molecule, i.e., the long range fraction of time the molecule spends in each subpopulation. Then:*

$$\pi_r : \pi_a : \pi_q = m_r f_r : f_a : m_q f_q \tag{32}$$

*Proof.* Like in Theorem 2, we consider the discrete-time single lineage chain (Section A.1) applied to the three-population model. Restricting to this model, the stochastic matrix becomes:

$$P = \begin{bmatrix} 1 - \frac{f_a}{f_r}\mu_b\delta t & \frac{f_a}{f_r}\mu_b\delta t & 0 \\ (1+p)\frac{f_r}{f_a}\mu_r\delta t & 1 - ((1+p)f_r\mu_r + \mu_a' f_q)\frac{\delta t}{f_a} & \mu_a'\frac{f_q}{f_a}\delta t \\ 0 & \mu_a\frac{f_a}{f_q}\delta t & 1 - \mu_a\frac{f_a}{f_q}\delta t \end{bmatrix} \tag{33}$$

Solving $\pi^T P = \pi^T$ for the stationary distribution $\pi = (\pi_r, \pi_a, \pi_q)$, gives us, for the $\pi_r$ equation:

$$\begin{aligned} & \left(1 - \frac{f_a}{f_r}\mu_b\delta t\right)\pi_r + (1+p)\frac{f_r}{f_a}\mu_r\delta t\pi_a = \pi_r \\ \implies & \frac{f_a}{f_r}\mu_b\pi_r = (1+p)\frac{f_r}{f_a}\mu_r\pi_a \\ \implies & \pi_a = \left(\frac{f_a}{f_r}\right)^2 \frac{\mu_b}{(1+p)\mu_r}\pi_r \end{aligned} \tag{34}$$

Since $f_a/f_r = \frac{\mu_{d,r}+p\mu_r}{\mu_b}$ (Equation 5), we substitute once to obtain:

$$\pi_a = \frac{f_a}{f_r}\frac{\mu_{d,r}+p\mu_r}{(1+p)\mu_r}\pi_r = \frac{f_a}{f_r}\frac{\pi_r}{m_r} \tag{35}$$

Similarly, looking at the $\pi_q$ equation:

$$\begin{aligned} & \mu_a'\frac{f_q}{f_a}\delta t\pi_a + \left(1 - \mu_a\frac{f_a}{f_q}\delta t\right)\pi_q = \pi_q \\ \implies & \mu_a\frac{f_a}{f_q}\pi_q = \mu_a'\frac{f_q}{f_a}\pi_a \\ \implies & \pi_q = \left(\frac{f_q}{f_a}\right)^2 \frac{\mu_a'}{\mu_a}\pi_a, \end{aligned} \tag{36}$$

and substituting $\frac{f_q}{f_a} = \frac{\mu_a}{\mu_{d,q}+\mu_a'}$ (Equation 5):

$$\pi_q = \frac{f_q}{f_a}\frac{\mu_a'}{\mu_a'+\mu_{d,q}}\pi_a = \frac{f_q}{f_a}m_q\pi_a \tag{37}$$

Combining 35 and 37 yields the desired result:

$$\pi_r : \pi_a : \pi_q = m_r f_r : f_a : m_q f_q \tag{38}$$

$\square$

We see that the backwards-in-time dwell times $\pi$ are strongly related to the forwards-in-time dwell times $f$, as well as the mixing parameters $m_r, m_q$.

#### D. Controlling the coalescent rate.

Unless otherwise specified, from here onwards we work within the three-population model framework. It is clear how to control the coalescence rate through the classical factor $\mathcal{F}_c = \frac{2\mu_{turn}}{N^2}$: alter the turnover rate $\mu_{turn}$, or alter the total population size $N$. One can do the former while changing nothing within the bursting or subpopulation factors by simply multiplying the constants $\mu_r, \mu_d^\alpha, \mu_a, \mu_a'$ by a constant $k$. There seem to be non-trivial ways to change the coalescent rate too, however, through the subpopulation and bursting factors $\mathcal{F}_s = \frac{\pi_a}{f_a}$, $\mathcal{F}_p = \frac{p\mu_{d,r}+\mu_r}{\mu_{d,r}+p\mu_r}$, *without altering any classical factors*. How to do this, however, is not as clear as with the classical factors. With regards to the subpopulation factor, for instance, what effect will increasing $f_a$ have? Increasing the active size will increase the denominator of $\mathcal{F}_s$, but will also increase the numerator $\pi_a$: which of these effects is stronger? There could also be ways of altering the level of mixing between subpopulations without altering the subpopulation sizes: what effect would this have on $\mathcal{F}_s$? Finally, altering the preferential replication parameter $p$ will not only change the bursting factor $\mathcal{F}_p$, but also the subpopulation factor $\mathcal{F}_s$: this may also have a nuanced effect. In this section, we untangle these effects.

To that end, focussing on the subpopulation factor first, it is immediate from Theorem 4 that:

$$
\begin{aligned}
\mathcal{F}_s = \frac{\pi_a}{f_a} &= \frac{1}{f_a}\frac{f_a}{f_a + m_q f_q + m_r f_r} \\
&= \frac{1}{f_a + m_q f_q + m_r f_r},
\end{aligned}
\tag*{[39]}
$$

where we recall the active-inactive and active-replicating mixing parameters, $m_q$ and $m_r$, respectively, from Theorem 4. We see that the larger these mixing coefficients are, the smaller $\mathcal{F}_s$, and hence the coalescent rate, is. Focussing only on the active and inactive pool for now; since $m_q \leq 1$ and $f_a + f_r + f_q = 1$, it is clear that $\mathcal{F}_s$ is minimised with respect to these two subpopulations when $f_q = 0$, and $f_a = 1 - f_r$. In other words, the higher the proportion of active molecules, the smaller the coalescence rate. This isolates two subpopulation-related coalescent effects: mixing and subpopulation sizes. These are, in fact, two sides of the same coin: shrinking the inactive pool to 0, so that $f_q = 0, f_a = 1 - f_r$ yields:

$$
\mathcal{F}_s = \frac{1}{1 - f_r + m_r f_r} \text{ (two-population limit)},
\tag*{[40]}
$$

and similarly, setting the inactive-active mixing to $m_q = 1$ gives us:

$$
\mathcal{F}_s = \frac{1}{f_a + m_r f_r + f_q} = \frac{1}{1 - f_r + m_r f_r} \text{ (strong-mixing limit)}.
\tag*{[41]}
$$

In other words, these two limits are one and the same. The effect of increasing the active subpopulation to engulf the inactive is the same as the effect of increasing mixing between the active and inactive subpopulations. This seems intuitive: if two subpopulations are sufficiently well mixed, they are for all intents and purposes one subpopulation. Overall, we see that the a-priori complex and competing effects of the subpopulation factor can be summarised into two subfactors: a larger active pool, and stronger mixing between subpopulations lead to a slower coalescent rate.

##### *D.1. Preferential replication and the replicating subpopulation.*

We examine the more nuanced effects of preferential replication $p$, and the replicating subpopulation size $f_r$. Recall that $\mu_{coal} = \frac{2\mu_{turn}}{N^2}\mathcal{F}_s^2\mathcal{F}_p$, with $\mu_{turn} = N\mu_r f_r$ and $\mathcal{F}_p = \frac{p\mu_{d,r}+\mu_r}{\mu_{d,r}+p\mu_r}$. Beginning with an analysis of $f_r$, we see that increasing $f_r$ will decrease $\mathcal{F}_s$ (since $m_r > 1$), but will also increase the turnover rate $\mu_{turn}$, yielding two competing effects on the coalescent rate. Untangling this, we examine the effect of altering $f_r$ while keeping $\mu_{turn}$ constant. In this case, we rewrite $\mu_r = \frac{\mu_{turn}}{N f_r}$ and substitute into $\mathcal{F}_s$ to obtain:

$$
\mathcal{F}_s = \frac{1}{f_a + \frac{(1+p)\mu_{turn}/N}{\mu_{d,r}+p\mu_{turn}/(N f_r)} + m_q f_q}.
\tag*{[42]}
$$

Then, since $\mu_{d,r} < \mu_r = \mu_{turn}/(N f_r)$, we have:

$$
\frac{(1+p)\mu_{turn}/N}{\mu_{d,r} + p\mu_{turn}/(N f_r)} > \frac{(1+p)\mu_{turn}/N}{(1+p)\mu_{turn}/(N f_r)} = f_r,
$$

and so it follows that $\mathcal{F}_s$ is minimised when $f_r = 1$. Keeping $\mu_{turn}$ constant also has an impact on $\mathcal{F}_p$:

$$
\mathcal{F}_p = \frac{p\mu_{d,r} + \mu_r}{\mu_{d,r} + p\mu_r} = \frac{p\mu_{d,r} + \mu_{turn}/(N f_r)}{\mu_{d,r} + p\mu_{turn}/(N f_r)},
$$

but here too we see that this expression is minimised when $f_r = 1$. Overall, increasing $f_r$ while maintaining a constant $\mu_{turn}$ minimises the coalescent rate with respect to the subpopulation proportions (in particular, $f_a = 1$ is not the minimiser). In practice, however, under reasonable parametrisations, the difference in coalescent rate between the state $f_a = 1$ and $f_r = 1$ is minimal (Fig. 2B). Therefore, decreasing the inactive pool $f_q$ is most impactful for decreasing the coalescent rate, with the specific active-replicating ratio being of secondary importance. Further, in our data, the size of the replicating pool exhibits low posterior variation (Fig. 2E), so we focus more on the interplay between $f_a$ and $f_q$.

The effect of altering $p$ is non-trivial. Increasing $p$ will decrease $m_r$ (Equation 31), and hence increase $\mathcal{F}_s$ (Equation 39), and $\mu_{coal}$. In contrast, increasing $p$ will result in the preferential replication factor $\mathcal{F}_p$, and hence $\mu_{coal}$, to decrease. Overall, these induce competing effects on the coalescent rate. In general, the former effect dominates for low $p$, while the latter effect dominates for high $p$, producing a function with some local maxima (Fig. 2C). The position of the turning point, however, depends heavily on the remaining parameters (Fig. 2C). Intuitively, decreasing $p$ from 1 introduces a new coalescent process where molecules now need not both be in the active population to coalesce: one can be in the replicating subpopulation. This serves to increase the coalescent rate. As we keep decreasing $p$, however, we increase the time each lineage spends in the replicating subpopulation (as it keeps preferentially replicating), until, when tracking two lineages, both will be in the replicating subpopulation for the majority of their lineage history; i.e., in a state where they cannot coalesce with each other. In the extreme, as $p \to 0$, once a lineage enters the replicating subpopulation, it will hardly ever leave, dropping the coalescence rate to near 0 (indeed, if $\mu_{d,r} = 0$, then $p \to 0 \implies \mu_b \to 0$, and the lineage will, in fact, never leave the replicating population, and the coalescent rate becomes exactly 0). The effect of $p$ is therefore complex. However, in practice, the effects of mixing and subpopulation sizes seems to dominate the posterior parametrisations, with the effect of $p$ being negligible, as we explore in the next section.

***D.2. The fixation probability.*** It is instructive to write the fixation probability within the three-population model in terms of the mixing parameters, for different choices of initial subpopulation. Initialising a mutant in subpopulation $\mathcal{N}_\alpha$, we will have fixation probability $p_{fix,\alpha} = \frac{1}{N}\frac{\pi_\alpha}{f_\alpha}$. We can thus use Equation 32 to conclude:

$$
\begin{aligned}
p_{fix,r} &= m_r \frac{1}{N}\frac{\pi_a}{f_a} \\
p_{fix,a} &= \frac{1}{N}\frac{\pi_a}{f_a} \\
p_{fix,q} &= m_q \frac{1}{N}\frac{\pi_a}{f_a}.
\end{aligned}
\tag*{[43]}
$$

In other words, if a mutant begins in a subpopulation other than the active, its fixation probability is simply scaled by the relevant mixing parameter.

#### 3. Simulations, Parameter Pulses and SSD

Here we detail specifics behind all simulations performed. Stochastic models were coded in Python and simulated using the Gillespie algorithm (11), and all code is available at https://github.com/Wendaroo/mtDNA-coalescent-dynamics. We begin with how we quantitatively fit our three-population model to data.

**A. Approximate Bayesian Computation.** Our fitting procedure follows Wolf et al. almost exactly: for in-depth methodology, see their Supplemental Information Section 3 (1). Here, we give an overview of their dataset and inference pipeline, and highlight the differences in our prior choices. Approximate Bayesian Computation (ABC) is a simulation-based inference technique which, by repeatedly simulating a model and comparing its outputs to real data, allows you to infer posterior parameter distributions from prior distributions in the Bayesian sense. Using this technique, we fit our three-population model to the pulse-chase experiments on quiescent human fibroblast cells of Wolf et. al, using their same methodology (i.e., same summary statistics, distance function, and acceptance threshold, with the only differences being in the choice of stochastic model and parameter priors).

The dataset consists of a total of 647 quiescent human fibroblast cells over 3 independent experimental assays, incubated with 5-ethynyl-2’-deoxyuridine (EdU), a thymidine analogue which, when a mtDNA replicates, tags the daughter molecules, producing mtEdU. 382 of these cells underwent a ‘pulse’ experiment (pulse cells), whereby their mtDNA pool was allowed to proliferate for up to 24 hours under the presence of EdU, and the number of tagged and untagged molecules was recorded for 4 time points. The remaining 265 cells underwent a ‘pulse-chase’ experiment (pulse-chase cells), where their mtDNA proliferated for 24 hours under the presence of EdU, after which EdU was removed, and the cells were left for a further 4 days, and measured over 4 time points. Also measured was the intensity of the mtEdU signal for each individual molecule, from which an inference is able to be made on whether the molecule has replicated once (dimmer signal) or more than once (stronger signal). In measuring the accumulation of mtEdU during the pulse experiment, the reduction during the chase, the corresponding mtEdU intensities, and fitting stochastic models to this data, strong insights are able to be drawn on the nature of mtDNA dynamics.

In fitting to this dataset, other than the EdU intensity distribution which we take from all three assays (due to limited data, see Wolf et al.(1)), only the data from the two assays is fitted to, with the third being left as a validation set. $N_{opt}$ is set to be linear in terms of the mitochondrial network volume $l$; $N_{opt} = \beta_0 + \beta_1 l$, as observed in the data, and $\beta_0, \beta_1$ are fit using a Bayesian linear regression to the first two assays. Following this, we set priors (Table 1) for the remaining parameters, and fit our model to the pulse cells, using summary statistics

$$S_{pulse} = \{\bar{E}^{1}_{pulse}, \bar{E}^{3}_{pulse}, \bar{E}^{7}_{pulse}, \bar{E}^{24}_{pulse}, \bar{P}^{24}, S_{cs}\},$$

where $\bar{E}^t_{pulse}$ is the mean EdU number over assays 1 and 2 at time $t$ in the pulse data, $\bar{P}^{24}$ is the mean singly replicated proportion over all 3 assays at 24 hours after the beginning of the experiment, and $S_{cs} = 0$ is the *control strength statistic*; a measure of how much the distribution of mtDNA changes over the course of the experiment/simulation. This last summary statistic allows us to tune the control strength parameter $c$; for more details see Wolf et al.'s Supplemental Information Section 3.3. We perform $500,000$ simulations, and accept $0.1\%$, yielding 500 posterior samples.

Following this, pulse-chase cells were fit, with the summary statistics:

$$
\begin{aligned}
S_{chase} = \{&\bar{N}^{24}_{chase}, \bar{N}^{48}_{chase}, \bar{N}^{72}_{chase}, \bar{N}^{120}_{chase}, \\
&\bar{E}^{24}_{chase}, \bar{E}^{48}_{chase}, \bar{E}^{72}_{chase}, \bar{E}^{120}_{chase}, \\
&\overline{E^{24}_{chase}/N^{24}_{chase}}, \overline{E^{48}_{chase}/N^{48}_{chase}}, \overline{E^{72}_{chase}/N^{72}_{chase}}, \overline{E^{120}_{chase}/N^{120}_{chase}}, \overline{P^{24}}, \overline{P^{120}}, S_{cs}\},
\end{aligned}
\tag*{[44]}
$$

where $\bar{E}^t_{chase}$, $\bar{N}^t_{chase}$ are the mean mtEdU and mtDNA number over assays 1 and 2 at time $t$ in the chase data, respectively, $\overline{E^t_{chase}/N^t_{chase}}$ is the mean proportion tagged mtDNA over assays 1 and 2 at time $t$ in the chase data, and $\bar{P}^{120}$ is the mean singly replicated proportion over all 3 assays at 120 hours after the beginning of the experiment in the chase data. Again, $500,000$ simulations are performed, and 500 parameters are accepted. Note that we thus have 19 unique summary statistics for the final pulse-chase fit.

All of the above is so far in accord with Wolf et al.'s pipeline. Since our model has more parameters than theirs, however, we choose more priors for our inference. Rather than having each of the three degradation parameters act independently, we choose three biological regimes: equiprobable degradation ($\mu_{d,r} = \mu_{d,a} = \mu_{d,q}$), inactive degradation ($\mu_{d,r} = \mu_{d,a} = 0$), and active degradation ($\mu_{d,q} = 0$), with a prior putting equal probability on each. All other priors were generally uniform or log-uniform, and are given in Table 1. During the chase portion of the pulse-chase experiment, the cells move out of equilibrium and the copy number starts to drop; hence, the cellular parametrisation changes between the pulse and the chase phase. In modelling this, Wolf et al. demonstrate that the simplest fit is given by setting the migration parameters $\mu_a^{chase}, \mu_a'^{chase}$ to 0, as well as replication $\mu_b^{chase} = c^{chase} = 0$, and that degradation must be on the inactive population during this phase (i.e., $\mu_{d,r}^{chase} = \mu_{d,a}^{chase} = 0$) (this must be the case for the mtEdU population to drop faster than the mtDNA population as observed in the data); here, we do the same. In their model, degradation was only on the inactive population for both the pulse and the chase, and they found that these parameters need not be decoupled for a good fit (i.e., they set $\mu_{d,q} = \mu_{d,q}^{chase}$). Here, since our pulse model has three different degradation regimes, while our chase model is restricted to inactive degradation, we find it more natural to impose a decoupled prior for the chase-phase inactive degradation rate $\mu_{d,q}^{chase}$. Like in Wolf et al., priors for the pulse portion of these pulse-chase cells are given by a small perturbation of the posteriors of the pulse cells, encapsulating the fact that the parametrisations for the pulse portion of the pulse-chase cells should not be markedly different from the pulse cells. All priors for the pulse-chase cells are summarised in Table 1. Since the parameters $\beta_0, \beta_1$ were estimated from a Bayesian linear regression, and many parameters in the chase phase were set to either be the same as their pulse counterpart or 0, the final pulse-chase cells had 9 parameters to fit (see Table 1), and 19 summary statistics with which to do so. For the pulse cells, we have 8 parameters, and only 6 summary statistics, thus, we expect degeneracy when the model is fit to the pulse data only, and only take the pulse-chase fit as the final model fit.

Posterior distributions are given in Fig. S2. In accord with Wolf et al., we find that fitting solely to the pulse cells gives a high degeneracy fit (Fig. S2A,B), while subsequently fitting to the pulse-chase cells reduces this degeneracy significantly (Fig. S2C,D), as expected. Although the parameter $\mu_b$ is not an independent parameter, and is set according to Equation 4, we display its covariation with the other parameters also (Fig. S2E), and note that it covaries the most with $\mu_a$. Interestingly, we find that the highest probability degradation regime is inactive degradation (Fig. S2F), with the lowest probability regime being active degradation, supporting previous models (1, 3, 4). Along with this, we find a large posterior mass on $\mu_a' = 0$, indicating that a rate of movement from the inactive to the active population is not necessary for a fit to this data, also in accord with Wolf et al. We also plot posteriors over the relative subpopulation sizes, which show similar results to Wolf et al. (Fig. S2G). One mild difference we find in this fit as compared to that of Wolf et al. is that the preferential replication parameter is inferred to be larger here (posterior mean of 0.5 as opposed to 0.3), implying a 0.5 probability of repeated replication rather than 0.7. This seems to arise not from the increased complexity of our model but from the decoupling between the chase-phase degradation rate $\mu_{d,q}^{chase}$ and the pulse phase degradation rate $\mu_{d,q}$. Where Wolf et al., set these to be equal, we have them decoupled, but indeed, we see a clear visual correlation between $\mu_{d,q}^{chase}$ and $p$ (Fig. S2C, top-right), with $p$ decreasing to 0.3 as $\mu_{d,q}^{chase}$ increases to the posterior mean of its pulse-phase analogue $\mu_{d,q}$. In any case, although we infer preferential replication to be slightly weaker, we infer it to be nevertheless prominent.

To validate our model, we perform posterior predictive plots and validation with the third experimental assay for which only the intensity data was used in the ABC fitting (Fig. S3). Visually, we see a good model fit to the ABC summary statistics for both the training cells (Fig. S3A,D) and the validation cells (Fig. S3B,E). Further, simulating each cell in the training group and the validation group over the 500 posterior samples and comparing the distribution of ABC distance (where a smaller distance implies a better fit), we find considerable overlap between training and validation distances, indicating an acceptable discrepancy (Fig. S3C, F).

**B. Parameter-coalescent correlations.** Using our fitted parameter posteriors, we probe the covariation between individual stochastic parameters and the coalescent rate, along with their covariation with the subpopulation factors of $f_a$ and $m_q$. First, we see a clear negative correlation between mixing $m_q$ and the scaled coalescent rate $\mu_{coal}^{scaled} := N\mu_{coal}$ (scaled to remove its dependency on $N$ - note that $\mu_{turn} = Nf_r\mu_r$ scales with $N$, so that $\mu_{coal}$ scales with $1/N$) (Fig. S4A), as we expect. We see also that when mixing is small, then there is a strong positive correlation between $f_a$ and $\mu_{coal}^{scaled}$, while for strong mixing this correlation vanishes (Fig. S4A). The latter effect is indicative of the strong mixing limit (Equation 41), where the coalescent rate becomes independent of the subpopulation sizes. Next, we also see a clear positive correlation between the turnover rate and the coalescent rate. Finally, both the replicating-active mixing parameter $m_p$ and $\mathcal{F}_p$ seem to not meaningfully correlate with the coalescence rate, indicating that the effects of preferential replication tend to be drowned out by the comparatively stronger effects of subpopulation dynamics.

Next, we visualise the two dimensional parameter-coalescent rate marginals for each stochastic parameter (Fig. S4B). Recall that we had three degradation regimes for the priors: inactive death ($\mu_{d,r} = \mu_{d,a} = 0$), equiprobable death ($\mu_{d,r} = \mu_{d,a} = \mu_{d,q}$), and active death ($\mu_{d,q} = 0$). The degradation rate parameters have different coalescent rates for each of the three regimes (reflected by the three disconnected posterior regions), however, no correlation is visible between these parameters and the coalescent rate within any of the three regimes. Similarly, $\mu_r$ and $p$ do not seem to correlate with the coalescent rate, reaffirming that the effects of preferential replication on the coalescent rate are overwhelmed by the other factors. Visually, the parameters which display the strongest correlation with the coalescent rate are $\mu_a, \mu_b, c$ (when mixing is small), and $\mu_a'$. Since $\mu_b, c, \mu_a$ all correlate strongly with each-other however (Fig. S3D,E), these constitute the same effect. To untangle which of these parameters is the stiffest variable, we note that $c$, not appearing in the analytics, should not have an effect on the coalescent rate, and varying $\mu_b$ not alongside $\mu_a$ but rather alongside other parameters has different effects on the coalescent rate (see Section C). This effect therefore seems to be downstream of the migration parameter $\mu_a$ specifically.

Notably, $\mu_a$ only correlates with $N\mu_{coal}$ when $m_q$ is small, while $\mu_a'$ seems to correlate with $N\mu_{coal}$ in any case, seeming to suggest that $\mu_a$ influences $f_a$, while $\mu_a'$ influences $m_q$. Indeed, this is precisely what we see, with $\mu_a$ (and $\mu_b$) strongly correlating with $f_a$ (Fig. S4C), and $\mu_a'$ strongly correlating with $m_q$ (Fig. S4D), with the other parameters having much smaller or no noticeable effect. This suggests that it is the migration parameters $\mu_a, \mu_a'$ are responsible for controlling the subpopulation factors $f_a, m_q$, which in turn influence the coalescent rate.

**C. Parameter pulses.** We now probe the effects of temporarily altering a subset of the stochastic parameters. To begin, we detail the parameter change which allows for a temporary shift in the subpopulation subfactors but not the classical subfactors (see ‘subpopulation only bottleneck/pulsed’ in Fig. 3B-E). We begin with a posterior parametrisation in the inactive degradation regime, so that $\mu_{d,r} = \mu_{d,a} = 0$, and (substituting into Equation 4):

$$\mu_b = p\frac{\mu_{d,q}\mu_a}{\mu_{d,q} + \mu_a'}.$$

From this we obtain:

$$\begin{aligned}
f_r : f_a : f_q &= \frac{\mu_b}{p\mu_r} : 1 : \frac{\mu_a}{\mu_{d,q} + \mu_a'} \\
&= \frac{\mu_{d,q}\mu_a}{\mu_r(\mu_{d,q} + \mu_a')} : 1 : \frac{\mu_a}{\mu_{d,q} + \mu_a'} \\
&= \frac{\mu_{d,q}}{\mu_r} : \frac{\mu_{d,q} + \mu_a'}{\mu_a} : 1.
\end{aligned} \tag{[45]}$$

We will alter this parametrisation by setting the migration rate $\mu_a'$ to 0. This, intuitively, should decrease mixing, and potentially decrease the active subpopulation size, increasing the coalescence rate. However, it will also effect the per-capita turnover rate $\mu_{turn}^{pc} := f_r\mu_r$ if other parameters are not changed, as well as the total population size $N$ if $\mu_b$ is not changed to maintain the copy number control Equation 4. To keep $\mu_{turn}^{pc}$ and $N$ constant, we will alter $\mu_{d,q} \rightarrow \tilde{\mu}_{d,q}, \mu_b \rightarrow \tilde{\mu}_b$ alongside $\mu_a' \rightarrow 0$. We now compute precisely what values to set $\tilde{\mu}_{d,q}, \tilde{\mu}_b$ to obtain this effect. First, we have for the original parametrisation:

$$\mu_{turn}^{pc} = f_r\mu_r = \frac{\mu_{d,q}}{\frac{\mu_{d,q}}{\mu_r} + \frac{\mu_{d,q}+\mu_a'}{\mu_a} + 1}.$$

This must remain constant under our altered parametrisation, so:

$$\mu_{turn}^{pc} = \frac{\tilde{\mu}_{d,q}}{\frac{\tilde{\mu}_{d,q}}{\mu_r} + \frac{\tilde{\mu}_{d,q}}{\mu_a} + 1},$$

which we can rearrange to obtain:

$$\tilde{\mu}_{d,q} = \frac{\mu_{turn}^{pc}}{1 - \mu_{turn}^{pc}(\frac{1}{\mu_r} + \frac{1}{\mu_a})}, \tag{[46]}$$

giving us our value for $\tilde{\mu}_{d,q}$. To obtain $\tilde{\mu}_b$, we simply use Equation 4, which, since $\mu_a' \rightarrow 0$, reduces to:

$$\tilde{\mu}_b = p\mu_a. \qquad [47]$$

Altering the parameters in this way achieves the desired effect of altering the subpopulation subfactors but not the classical subfactors.

We now probe the out-of-equilibrium effects of altering each of the stochastic model parameters on the coalescent rate factors (Fig. S5). In Fig. 3, we began with a parameter in the inactive degradation regime ($\mu_{d,r} = \mu_{d,a} = 0$), since this regime has the highest posterior probability (Fig. S2F). Altering the parameter $\mu_r$ in this regime, however, along with the other replicating parameters $p, \mu_{d,r}$ lead to less interesting results, as both $m_r$ and $\mathcal{F}_r$ are independent of $\mu_r$. We therefore begin with a parameter in the equiprobable degradation regime ($\mu_{d,r} = \mu_{d,a} = \mu_{d,q}$) before altering each individual parameter here.

Since we are not manually altering $\mu_b$ alongside these parameters, Equation 4 will be temporarily broken, and the total population size $N$ will change accordingly. Although $\mu_b$ is not manually altered, as $N$ changes, $\lambda_b$ will automatically change to counterbalance the shift due to its feedback law (Equation 2), until the cell reaches a new equilibrium copy number, and $\lambda_b$. We simulate a cell for 2 years, and alter one of the stochastic parameters for central third of the simulation, as in Fig. 3B.

Unlike altering $\mu_a$ and $\mu_a'$, which have complementary effects on the coalescent rate factors (Fig. 3B, Fig. S5), altering the other parameters seems to, in general, induce a coalescent rate-increasing effect in some of the factors, and a decreasing effect in others (Fig. S5). Increasing $\mu_{d,q}$, for instance, results in a decrease in $N$, $m_q$ and an increase in $\mu_{turn}$ per capita, all contributing to an increased coalescent rate, but also a decrease in $f_q$, contributing to a decreased coalescent rate. (Fig. S5A). Taken together, the former effects are stronger, increasing the coalescence rate in (Fig. S5B). Increasing $\mu_{d,a}$ has a similar but blunted effect, probably due to the active population being smaller than the inactive population in general, meaning a larger parameter change is needed to correspond to the same global rate change. Altering any of the replicating subpopulation parameters, either $p$, $\mu_{d,r}$ or $\mu_r$, results in an increased coalescent rate through $N$ and $m_r$, but a decreased coalescent rate through the bursting factor $\mathcal{F}_p$ (Fig. S5A). For this parameter choice, interestingly, the latter factor seems to have a stronger effect, decreasing the fixation rate overall through the bursting factor $\mathcal{F}_p$, even though total population size $N$ has decreased (Fig. S5B).

The competing effects of altering these parameters grants an explanation for their lower correlation with the coalescent rate than the migration parameters, which, in contrast, induce complementary effects in bottlenecking the coalescent rate. Finally, the $\lambda_b$ was automatically altered in response to these parameter changes in order to maintain copy number control, but only with certain parameters do we see an effect on $f_a$, with the strongest being $\mu_a$ (Fig. 3B) (although if starting from a parameter in the equiprobable degradation regime, altering $\mu_a'$ also significantly affected $f_a$ (Fig. S5A)), giving justification to our conclusion in Section B that $\mu_a$ is the primary driver of $f_a$, rather than $\mu_b$.

**D. Exogenous mtDNA, Stochastic Survival of the Densest, and mixing.** We probe the effects of adding a large quantity of exogenous mtDNA to the active versus inactive subpopulation for every posterior sample, as opposed to just two different parametrisations (Fig. 3G), while still using the same methodology as Fig. 3G (see methods), as well as probing the subpopulation copy number and heteroplasmy trajectories for the slow mixing parameter of Fig. 3G. Specifically, we place copy number control on the combined active and replicating population rather than the total copy number. Although the general trends are the same with either choice, we make this choice to avoid a pathological behaviour when adding a large amount of molecules to the inactive population. We find that with global control the large initial copy number causes $\lambda_b$ to become 0, and the active population can in some cases fully deplete via degradation or migration to the inactive population, hence causing, if $m_q = 0$, the whole mtDNA population to deplete. This behaviour is avoided if the cell controls only the replicative pool. We set the optimal replicative copy number to be small, for computational purposes, $N_{opt} = 100(f_a + f_r)$ (so the optimal total copy number is 100). Since this value is smaller than any of the observed cells from Wolf et al. (1), it is smaller than our logarithmic birth rate allows, since (Equation 2 requires $N, N_{opt} > \beta_0 \approx 304$), so we set the birth rate to have simple form $\lambda_b = \mu_b + c(N_{opt} - N)$ (implicitly set to be 0 if $\lambda_b < 0$). We manually set $c = 0.05$, as we observe that this value is strong enough for cells to adequately maintain their copy number whilst still displaying some variation (Fig. S7A), while all other posterior parameters are kept the same.

We see, for the slow mixing parameter of Fig. 3G, adding the exogenous mtDNA to the inactive population yields a slow drop in copy number in the inactive pool, and a slow drop in the mutant heteroplasmy in general, as the mutant degrades before mixing into the replicative pool (as mixing is low) (Fig. S6A). In contrast, adding the exogenous mtDNA to the active pool causes a simultaneous drop and increase in the active and inactive pool copy number, respectively, but overall a global copy number decrease, as molecules migrate into the inactive pool and degrade to rebalance the populations (Fig. S6B). In this case, the global heteroplasmy does not drop, since the exogenous mtDNA is initialised in a pool where it is able to proliferate. Overall, we gain some intuition for the mechanics of why the fixation probability differs so drastically depending on which subpopulation the mtDNA is added to.

Looking now at the fixation probabilities of every posterior parameter, we see that, in general, the posterior predictive fixation probability is larger if the exogenous molecules are added to the active subpopulation, and larger if more exogenous mtDNA is added (i.e., a higher initial heteroplasmy $h_{init}$) (Fig. S7B). Along with a larger absolute fixation probability, a higher initial heteroplasmy also generally widens the gap between the fixation probability of active versus inactive (Fig. S7B, right), making placing the molecules into the correct subpopulation even more important. Intuitively, we see that a large portion of the posterior variation is captured through the mixing parameter $m_q$, with lower levels of mixing corresponding to a larger difference in fixation probability between active and inactive, with very high mixing effectively removing this trend (Fig. S7C). This corresponds to what we would expect in equilibrium analytically: suppose we initialised a cell with a mutant of global heteroplasmy $h$ in the active subpopulation. Then its heteroplasmy in the active subpopulation is $hN/N_a = h/f_a$, and we obtain fixation probability (using Equation 28):

$$p_{fix}^{active} = \frac{h}{f_a}\pi_a$$

If we instead initialised it in the inactive subpopulation, then we obtain similarly:

$$p_{fix}^{inactive} = \frac{h}{f_q}\pi_q = h\frac{\pi_a}{f_a}m_q,$$

where the last equality follows from Equation 32. Hence, the difference in probabilities is given by:

$$\Delta p_{fix} = h\frac{\pi_a}{f_a}(1 - m_q), \tag{48}$$

illustrating a strong positive dependence on the initial heteroplasmy $h$, and a strong negative dependence on the mixing parameter $m_q$. Recall that $0 \leq m_q \leq 1$, and that our fits suggest that $m_q$ is small in general (Fig. 2E), indicating that this difference in fixation probability could be marked in real cells. Quantitatively comparing these equilibrium probabilities to our non-equilibrium probabilities, we see that the two align when mixing is strong, or if the mtDNA is added to the inactive population (Fig. S7D). If, in contrast, mixing is low and molecules are added to the active subpopulation, we see the interesting effect of the out-of-equilibrium fixation probability being generally lower than the in-equilibrium fixation probability (Fig. S7D).

Next, we similarly explore the effects of SSD for every posterior parametrisation of our model, although here, we do not attempt to derive analytics. We use the same methodology as in Fig. 3I (see methods), initialising mutant heteroplasmy at 0.5, simulating for 6 months, and recording the final heteroplasmy for each posterior parameter, under strong SSD ($\delta = 0.15$). We observe that not every parametrisation displays SSD, but in general, parametrisations with non-zero mixing $m_q > 0$ do, finishing with a greater heteroplasmy than initialised (Fig. S7E). In fact, the stronger the rate of mixing, the stronger the effects of SSD tend to be. Overall, this demonstrates that dense mutants can spread to fixation at a higher than normal rate due to subpopulation structure under a wide-range of posterior parametrisations.

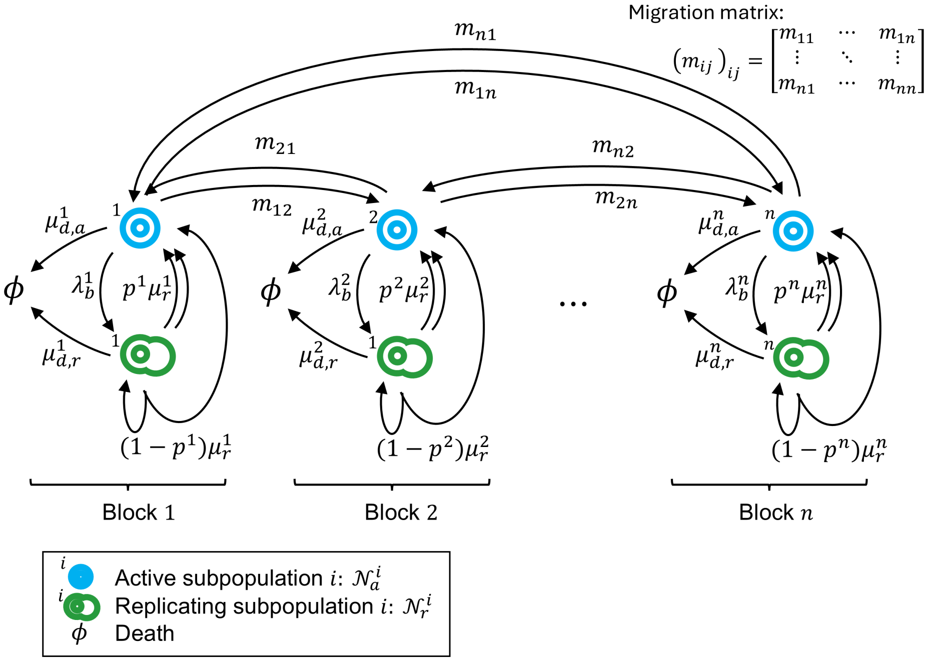


**Fig. S1. The $2n$-population model.** Single arrows indicate a movement event between subpopulations. Double arrows indicate a doubling and movement event, with each arrow representing the movement of each daughter mtDNA. Labels are Poisson rates.

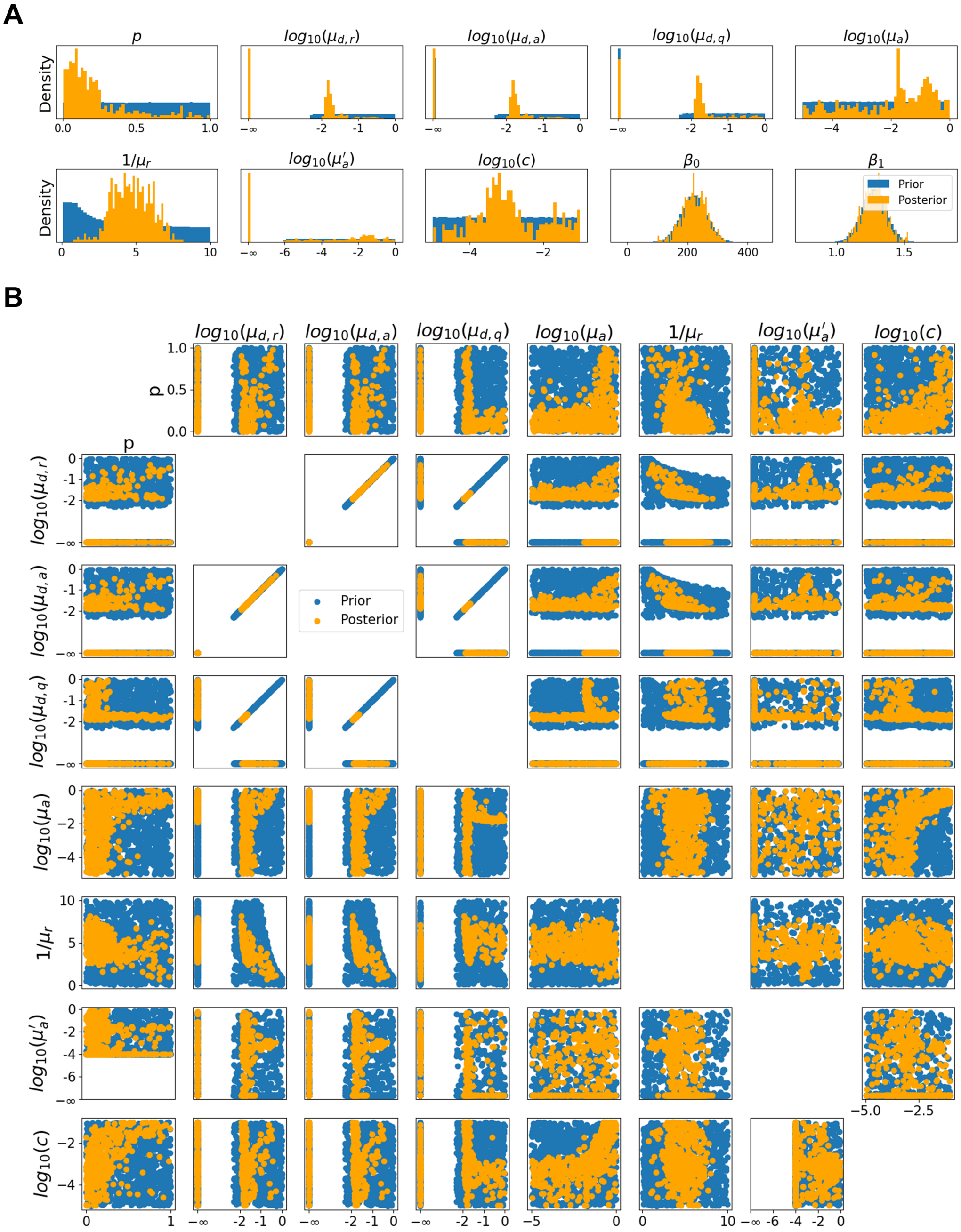

A
$p$
$log_{10}(\mu_{d,r})$
$log_{10}(\mu_{d,a})$
$log_{10}(\mu_{d,q})$
$log_{10}(\mu_a)$
Density
0.0 0.5 1.0
−∞ -2 -1 0
−∞ -2 -1 0
−∞ -2 -1 0
−4 −2 0
$1/\mu_r$
$log_{10}(\mu'_a)$
$log_{10}(c)$
$\beta_0$
$\beta_1$
Density
Prior
Posterior
0 5 10
−∞ -6 -4 -2 0
−4 −2
0 200 400
1.0 1.5
B
$log_{10}(\mu_{d,r})$
$log_{10}(\mu_{d,a})$
$log_{10}(\mu_{d,q})$
$log_{10}(\mu_a)$
$1/\mu_r$
$log_{10}(\mu'_a)$
$log_{10}(c)$
p
1.0 0.5 0.0
p
$log_{10}(\mu_{d,r})$
0 -1 -2 −∞
$log_{10}(\mu_{d,a})$
0 -1 -2 −∞
Prior
Posterior
$log_{10}(\mu_{d,q})$
0 -1 -2 −∞
$log_{10}(\mu_a)$
0 −2 −4
$1/\mu_r$
10 5 0
$log_{10}(\mu'_a)$
0 -2 -4 -6 −∞
−5.0 −2.5
$log_{10}(c)$
−2 −4
0 1
−∞ -2 -1 0
−∞ -2 -1 0
−∞ -2 -1 0
−5 0
0 10
−∞ -6 -4 -2 0

**C**

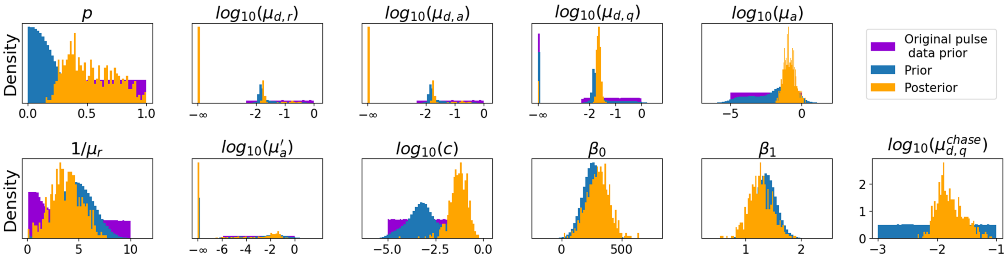

$p$
$log_{10}(\mu_{d,r})$
$log_{10}(\mu_{d,a})$
$log_{10}(\mu_{d,q})$
$log_{10}(\mu_a)$
Original pulse data prior
Prior
Posterior
Density
0.0 0.5 1.0
−∞ -2 -1 0
−∞ -2 -1 0
−∞ -2 -1 0
−5 0
$1/\mu_r$
$log_{10}(\mu_a')$
$log_{10}(c)$
$\beta_0$
$\beta_1$
$log_{10}(\mu_{d,q}^{chase})$
Density
0 5 10
−∞ -6 -4 -2 0
−5.0 −2.5 0.0
0 500
1 2
0 1 2
−3 −2 −1


**D**

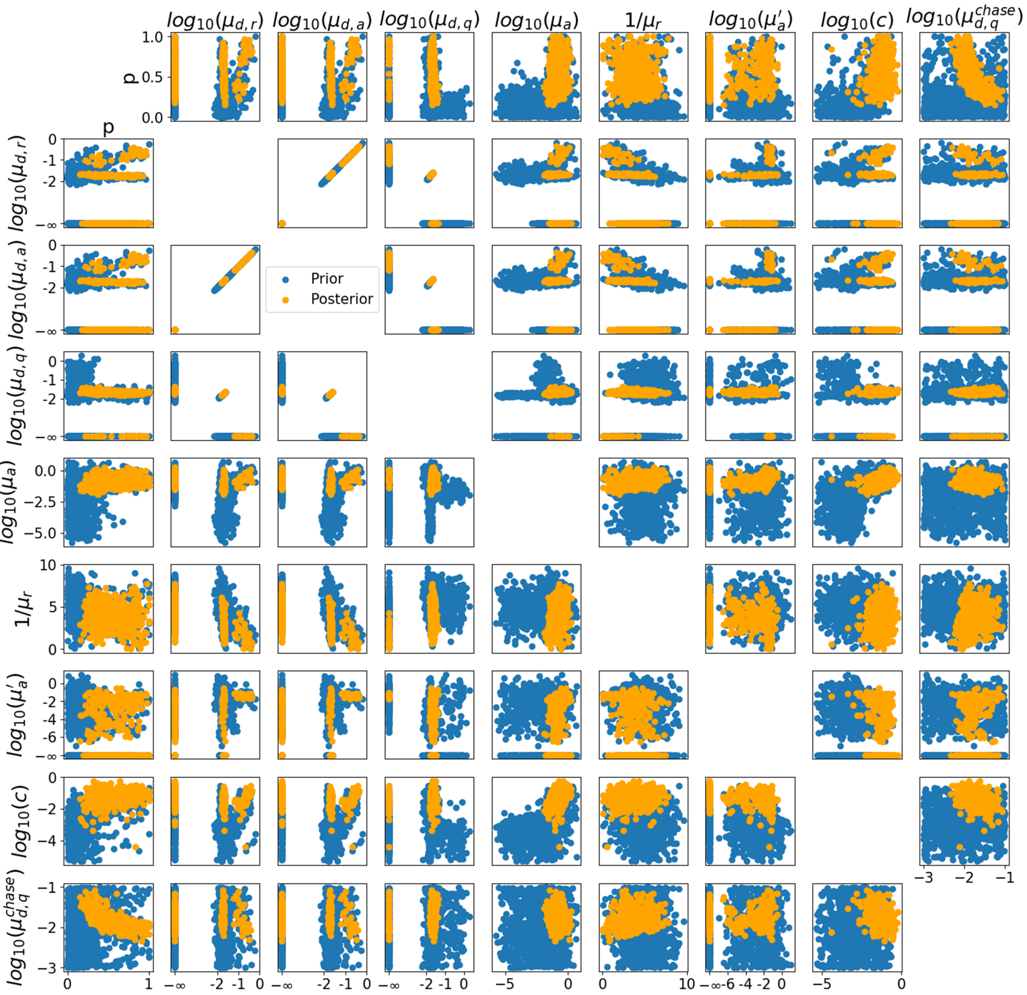

$log_{10}(\mu_{d,r})$
$log_{10}(\mu_{d,a})$
$log_{10}(\mu_{d,q})$
$log_{10}(\mu_a)$
$1/\mu_r$
$log_{10}(\mu_a')$
$log_{10}(c)$
$log_{10}(\mu_{d,q}^{chase})$
p
1.0 0.5 0.0
p
$log_{10}(\mu_{d,r})$
0 -1 -2 −∞
$log_{10}(\mu_{d,a})$
0 -1 -2 −∞
Prior
Posterior
$log_{10}(\mu_{d,q})$
0 -1 -2 −∞
$log_{10}(\mu_a)$
0.0 −2.5 −5.0
$1/\mu_r$
10 5 0
$log_{10}(\mu_a')$
0 -2 -4 -6 −∞
$log_{10}(c)$
0 −2 −4
−3 −2 −1
$log_{10}(\mu_{d,q}^{chase})$
−1 −2 −3
0 1
−∞ -2 -1 0
−∞ -2 -1 0
−∞ -2 -1 0
−5 0
0 10
−∞ -6 -4 -2 0
−5 0

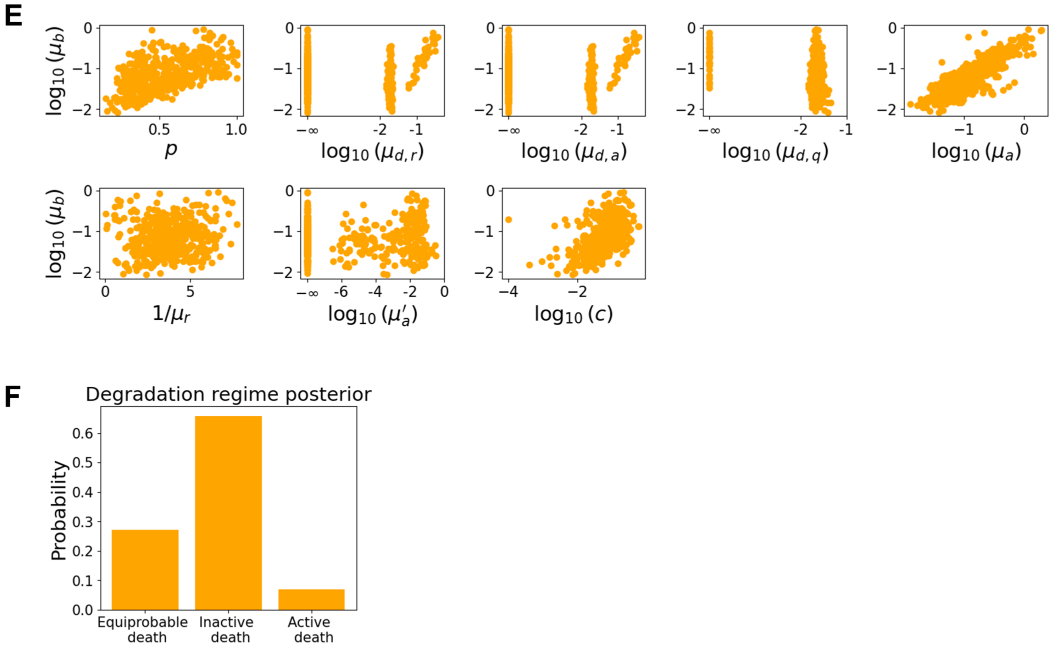


**Fig. S2. Approximate Bayesian Computation priors and posteriors.** Pulse cells one-dimensional (**A**) and two-dimensional (**B**) marginal distributions. A high level of degeneracy is observed due to higher dimensional parameter space to summary statistics space, rectified in the pulse-chase fit. **C,** Pulse-chase cells one-dimensional (**C**) and two-dimensional (**D**) marginal distributions, displaying reduced parameter degeneracy. **E,** Pulse-chase cells posterior parameters covariance with $\mu_b$. **F,** Pulse-chase cells degradation regime posterior, demonstrating the most likely regime being only inactive molecules able to degrade, followed by every molecule degrading equally, with very low probability on only active/replicating molecules degrading.

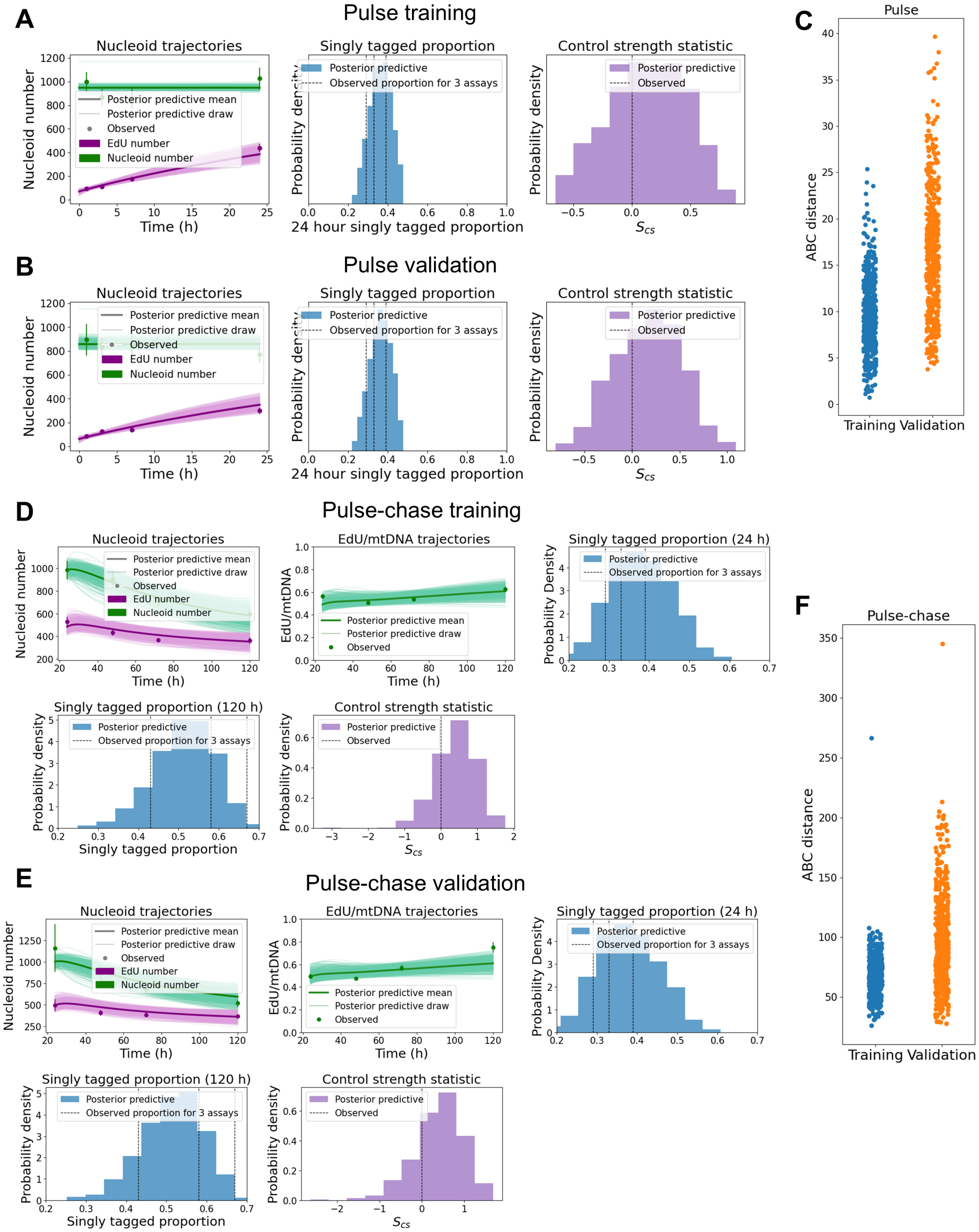


**Fig. S3. Approximate Bayesian Computation posterior predictive plots and validation,** displaying good agreement between simulations and data for both training and validation cells. **A,** Pulse training cells posterior predictive. **B,** Pulse validation cells posterior predictive. **C,** Training and validation ABC distances for the pulse cells. **D,** Pulse-chase training cells posterior predictive. **E,** Pulse-chase validation cells posterior predictive. **F,** Training and validation ABC distances for the pulse-chase cells.

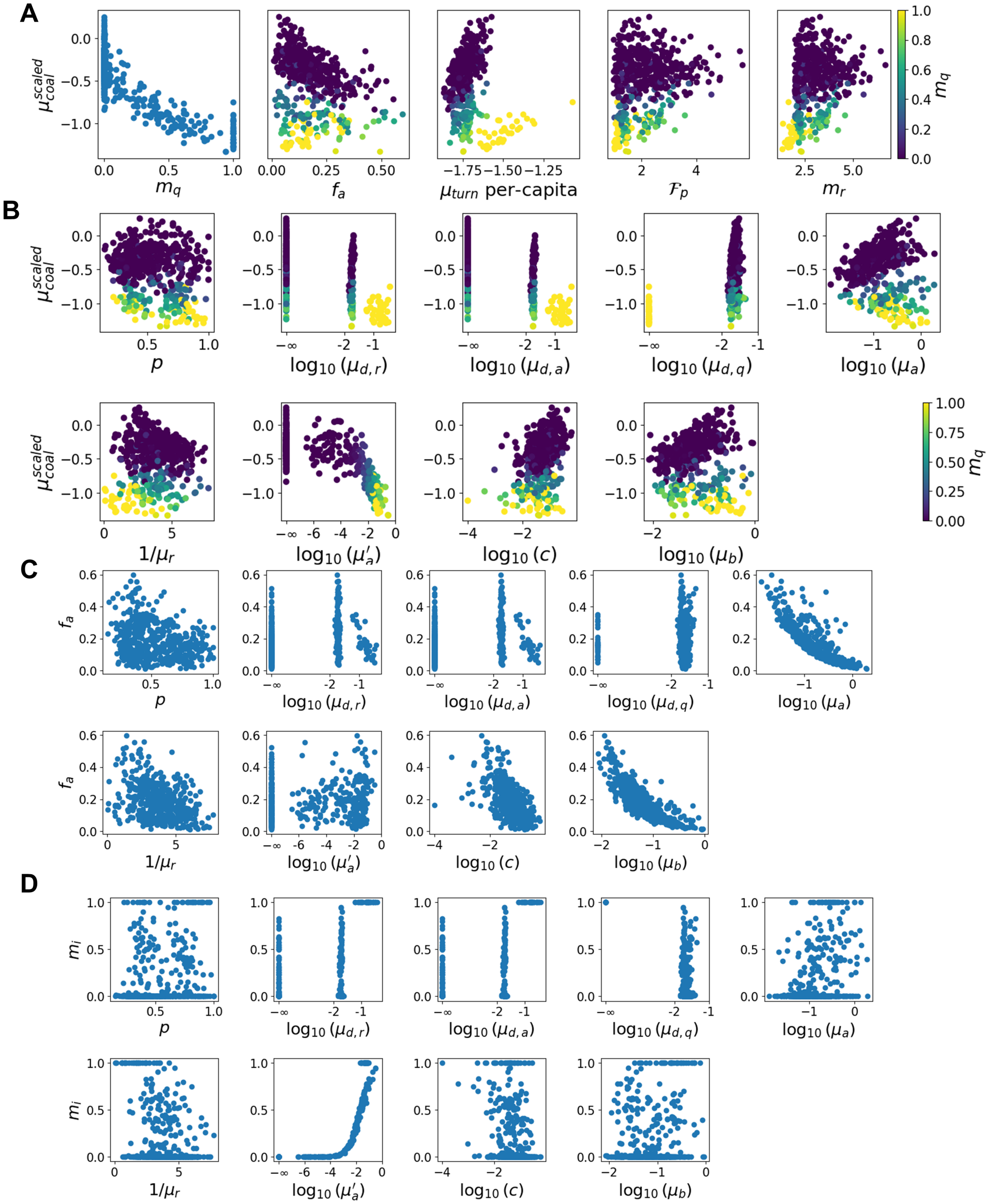



**Fig. S4. Parameter-coalescent rate factors covariation.** **A,** Covariance of subpopulation factors with the normalised coalescent rate, showing strong ($m_q$ dependent) correlation with the subpopulation and classical subfactors $m_q, f_a, \mu_{turn}$. **B,** Covariance of stochastic parameters with the normalised coalescent rate, with $\mu_a, \mu_a', \mu_b$ showing the strongest ($m_q$ dependent) correlation **C,** Covariance of the stochastic parameters with $f_a$. $\mu_a$ and $\mu_b$ display the strongest correlation. **D,** Covariance of the stochastic parameters with $m_q$. $\mu_a'$ displays the strongest correlation.

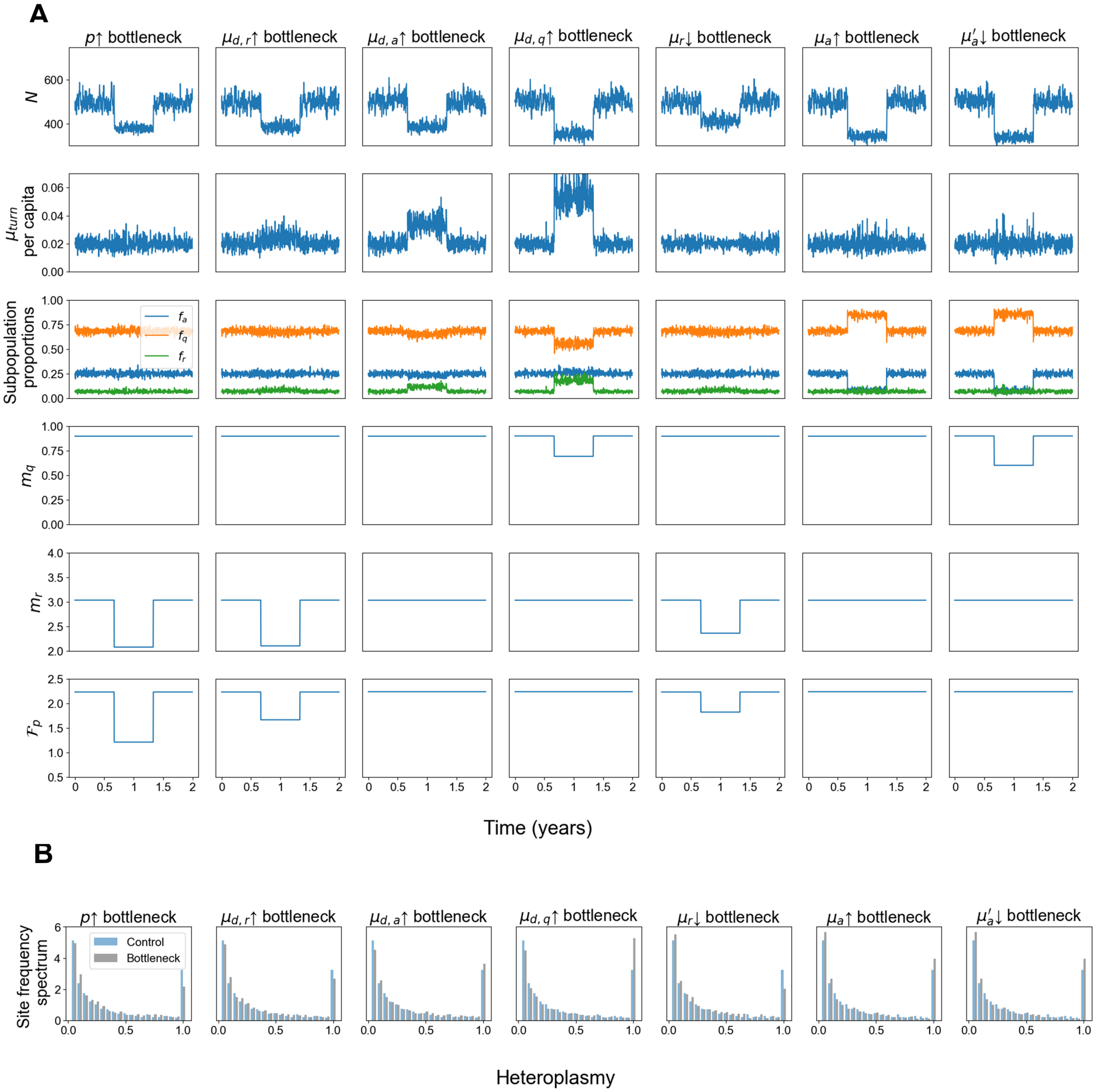


**Fig. S5. The effects of bottlenecking stochastic parameters on the coalescent rate factors.** Cells were simulated for $2$ years, and individual stochastic parameters were increased between years $2/3 - 4/3$. **A,** The effect of each parameter bottleneck on each of the classical, subpopulation, and bursting subfactors. For most parameter alterations, the subfactors induce competing effects on the coalescence rate, other than $\mu_a$ and $\mu_a'$, where each subfactor induces a complementary effect on $\mu_{coal}$. **B,** The induced site frequency spectrum from the bottlenecked model and the unperturbed model. The competing effects of the subfactors induce higher fixation rates in some parameter bottlenecks, and lower in others. For the migration parameters, the fixation rate increases from the combined effect of the subfactors.

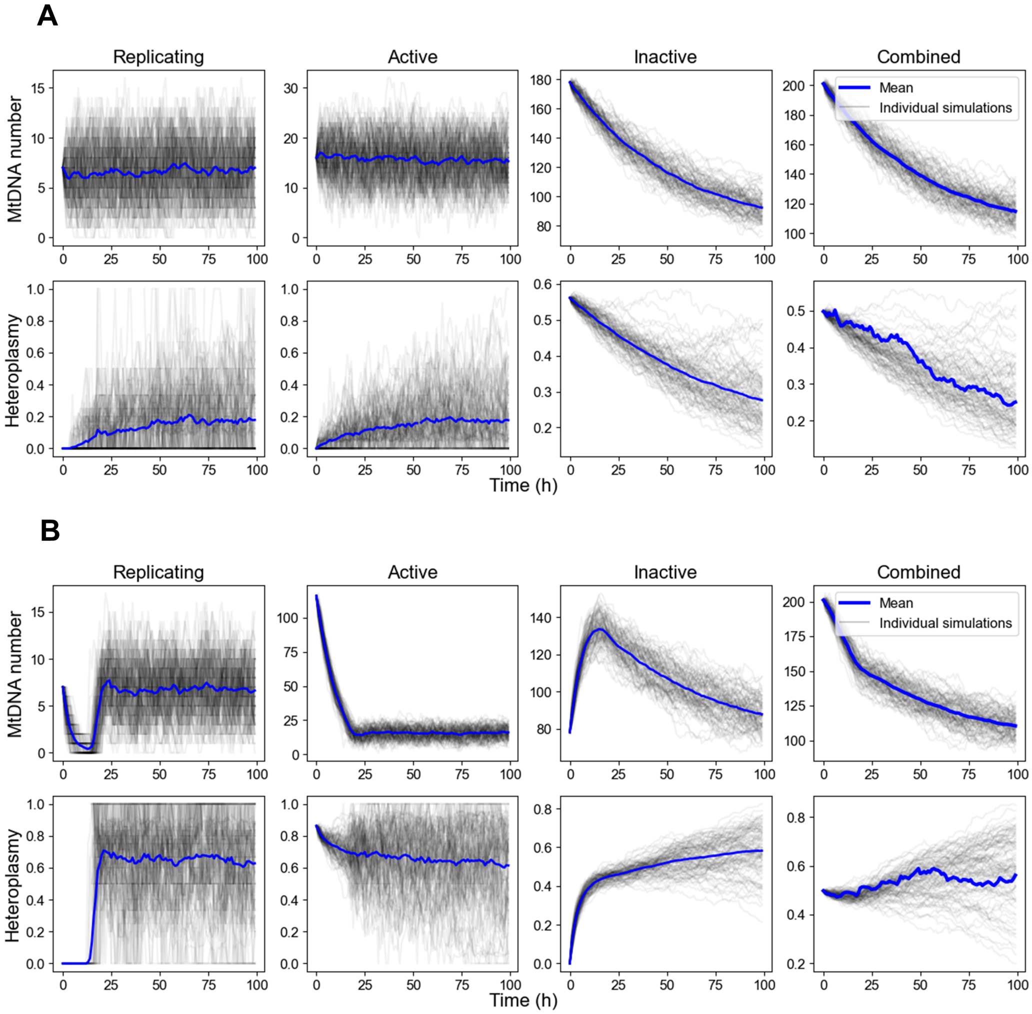


**Fig. S6. Subpopulation copy number and heteroplasmy trajectories in response to the addition of exogenous mtDNA for low mixing**. **A,** Copy number (upper) and heteroplasmy (lower) over time in the (left to right) replicating, active, inactive, and combined populations, after the addition of $100$ mtDNA to the inactive pool, showing global heteroplasmy falling. **B,** Likewise, but mtDNA is added to the active pool, showing global heteroplasmy mildly increasing. Mean trajectories were taken over $100$ simulations.

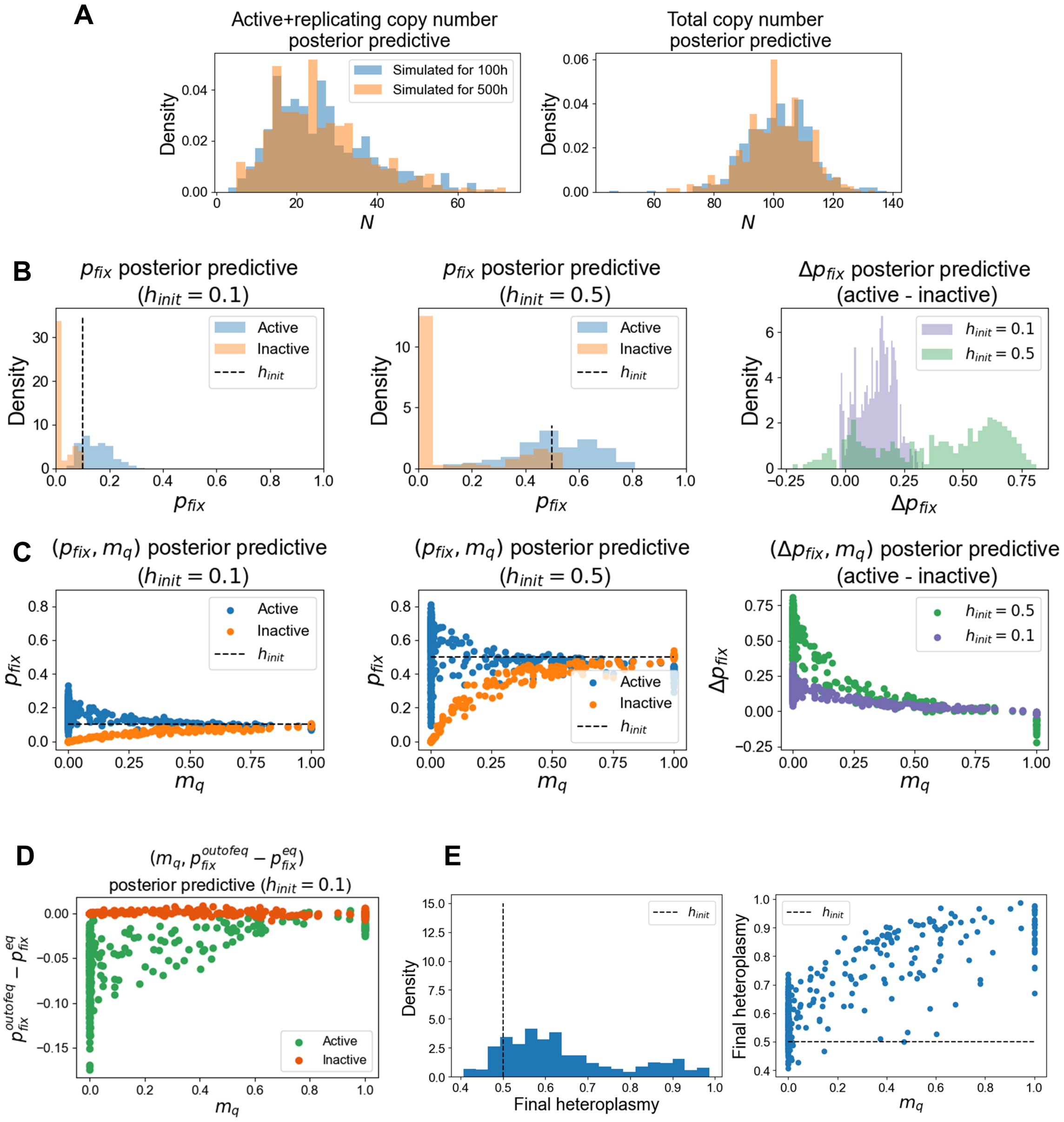


**Fig. S7. Mixing strongly influences the behaviour of exogenous mtDNA and of stochastic survival of the densest**. **A,** Posterior predictive copy number distribution for $c = 0.05$ for active+replicating control, after $100h$ and $500h$, displaying adequate control while still having some variability. **B,** Posterior predictive of fixation probability if exogenous mtDNA is added to the active vs inactive subpopulations for initial heteroplasmy $0.1$ (left) and $0.5$ (middle), and the difference between the inactive and active fixation probabilities (right). **C,** As in (A), but displaying the joint posterior predictive with mixing ($m_q$). In general, exogenous mtDNA has a higher probability of fixing if more is added, and if added to the active subpopulation, with this latter effect becoming more prominent at lower levels of mixing. **D,** Posterior predictive of the difference between the out-of-equilibrium fixation probability (simulated) and the in-equilibrium fixation probability (analytic), for initial heteroplasmy $h_{init} = 0.1$, with initialisations in the active and inactive subpopulations. For active initialisation, only feasible posterior samples with $f_a > 0.1$ were taken, and similarly $f_q > 0.1$ for inactive initialisation. Each data-point in (B), (C) and (D) are computed from the proportion of cells fixed out of $10,000$ simulated for a particular posterior parameter. **E,** Mean final heteroplasmy posterior predictive distributions, initialised with heteroplasmy $0.5$, with SSD ($\delta = 0.15$) as a univariate distribution (left), and a joint distribution with $m_q$ (right). Each data-point represents a mean over $10,000$ cells for a particular posterior parameter.

| | Pulse cells | Pulse-chase cells |
|---|---|---|
| $\beta_0, \beta_1$ | Posterior from Bayesian linear regression | |
| $c$ | $LogU(10^{-5}, 10^{-1})$ | Perturbed pulse cells posterior |
| $\mu_r$ | $1/U(0.1, 1/\max(0.1, \mu_{d,r}))$ | Perturbed pulse cells posterior |
| $p$ | $U(0, 1)$ | Perturbed pulse cells posterior |
| $\mu_a$ | $LogU(10^{-5}, 1)$ | Perturbed pulse cells posterior |
| $\mu'_a$ | if $\mu_{d,q} \neq 0 : \mu'_a \sim Ber(0.5) \cdot LogU(10^{-6}, 1)$<br>if $\mu_{d,q} = 0 : \mu'_a \sim LogU(10^{-6}, 1)$ | Perturbed pulse cells posterior |
| $\mu_{d,r}, \mu_{d,a}, \mu_{d,q}$ | $\mu_d \sim LogU(0.005, 1), r \sim U(\{1, 2, 3\})$,<br>if $r = 1, (\mu_{d,r}, \mu_{d,a}, \mu_{d,q}) = (\mu_d, \mu_d, \mu_d)$<br>if $r = 2, (\mu_{d,r}, \mu_{d,a}, \mu_{d,q}) = (0, 0, \mu_d)$<br>if $r = 3, (\mu_{d,r}, \mu_{d,a}, \mu_{d,q}) = (\mu_d, \mu_d, 0)$ | Perturbed pulse cells posterior |
| $\mu_{d,q}^{chase}$ | N.A | $LogU(10^{-3}, 10^{-1})$ |
| $p^{chase}$ | N.A | $p$ (unchanged from pulse) |
| $\mu_r^{chase}$ | N.A | $\mu_r$ (unchanged from pulse) |
| $\beta_0^{chase}, \beta_1^{chase}, \mu_b^{chase}$<br>$\mu_a^{chase}, \mu_a'^{chase}$<br>$\mu_{d,r}^{chase}, \mu_{d,a}^{chase}$ | N.A | 0 |

**Table S1. Priors for Approximate Bayesian Computation.** $LogU$ denotes a log-uniform distribution, $U$ denotes a uniform distribution, Ber denotes a Bernoulli. Within the $\mu_r$ prior the condition that $\mu_r > \mu_{d,r}$ (Section A) is implicitly enforced. Similarly, the $\mu'_a$ prior is constructed so that $\mu_{d,q}$ and $\mu'_a$ cannot both be $0$, but there is some probability that either one is. For the degradation rate priors, $r$ should be interpreted as selecting the degradation regime (equiprobable, inactive, or active, respectively). ‘Perturbed pulse cells posterior’ refers to sampling with replacement from the 500 accepted parameters from the pulse cells fit, before perturbing by a small Gaussian error (see Wolf et al. Supplementary Information 3.5 (1) for details). Degradation rate perturbations were enforced equally to every non-zero degradation parameter to maintain the degradation regime.

.
